# Allele-specific paired CRISPR excision of *C1QTNF5* restores RPE function in Late-Onset Retinal Degeneration

**DOI:** 10.64898/2026.11.28.769646

**Authors:** Ana Alonso-Carriazo Fernandez, Zaynab Butt, Ferran Cardoso Rodriguez, Thomas Burgoyne, Chloe M. Stanton, Casey Teo, Anna M. Staub, Baljean Dhillon, Ruchi Sharma, Mariya Moosajee, Susanne Kohl, Katarina Stingl, Kapil Bharti, Monte Radeke, Amanda-Jayne Francis Carr

**Affiliations:** UCL Institute of Ophthalmology, University College London, 11-43 Bath Street, London, EC1V 9EL, United Kingdom; The Institute of Cancer Research, 32 Oakleaf Avenue, Sutton, SM2 5GP, United Kingdom; Centre for Inflammation Research, Institute for Regeneration and Repair, University of Edinburgh, 4-5 Little France Drive, Edinburgh, EH16 4UU, United Kingdom; Institute for Genetics and Cancer, University of Edinburgh, Crewe Rd S, Edinburgh EH4 2XU; Institute for Neuroscience and Cardiovascular Research, University of Edinburgh, Edinburgh, Scotland, UK; Princess Alexandra Eye Pavilion, NHS Lothian, Chalmers St, Edinburgh EH3 9HA, Scotland, UK; National Eye Institute, 10 Center Drive, Bethesda, Maryland 20892, USA; Moorfields Eye Hospital, 162 City Road, London EC1V 2PD, United Kingdom; University Eye Hospital, Center for Ophthalmology, University Hospital Tübingen, Germany; Institute for Ophthalmic Research, Center for Ophthalmology, University Hospital Tübingen, Germany; Center for the Study of Macular Degeneration, Neuroscience Research Institute, University of California, Santa Barbara, California 93106, USA

**Author notes:** Correspondence should be addressed to AJC. Work was performed in London, UK., Corresponding Author Information – UCL Institute of Ophthalmology, 11043 Bath Street, London, EC1V 9EL, UK.

**Keywords:** Retinal pigment epithelium, CRISPR editing, late-onset retinal degeneration, allele-specific genome editing, C1QTNF5

## Abstract

Late-onset retinal degeneration (L-ORD) is a rare autosomal dominant retinal disease with no available treatments, caused by pathogenic variants in *C1QTNF5* that leads to progressive retinal pigment epithelium (RPE) dysfunction and subsequent vision loss. Due to the dominant-negative nature of *C1QTNF5* pathogenic variants, selective disruption of the mutant allele may represent a viable therapeutic strategy. Here, we identified shared and targetable single nucleotide variants in a cohort of patients with L-ORD and designed an allele-specific multiplex CRISPR approach to excise the mutant *C1QTNF5* allele. In patient-derived induced pluripotent stem cell (iPSC) lines carrying the prevalent p.Ser163Arg mutation, multiplex editing induced efficient mutant-allele excision with low frequencies of local indel formation. Edited iPSCs were differentiated into RPE cells and purified using a novel RPE cell sorting enrichment strategy. Allele-specific editing restored C1QTNF5 protein localization, and improved multiple disease-associated phenotypes, including barrier integrity and basal lamina abnormalities. Transcriptome changes observed in patient iPSC-RPE, including those associated with epithelial-mesenchymal transition and cytoskeletal organization, were restored following editing. These findings demonstrate the therapeutic potential of allele-specific CRISPR excision for L-ORD and establish a framework for treating genetically heterogeneous forms of autosomal dominant retinal disease that could delay, or even prevent, vision loss.

## Introduction

Late-onset retinal degeneration (L-ORD) is a rare autosomal dominant inherited retinal disease caused by pathogenic variants in *C1QTNF5*. Clinically, L-ORD is characterized by the progressive accumulation of sub-retinal deposits, retinal pigment epithelium (RPE) dysfunction, photoreceptor degeneration, and irreversible vision loss^1^. C1QTNF5 consists of a signal peptide domain, a collagen domain, and a gC1q domain. In healthy conditions, C1QTNF5 forms trimers by intertwining the collagen stalks into a triple helix, with the gC1q domains forming a ‘globular head’^2^ and can further multimerize into a bouquet-like octadecamer^3^. Several pathogenic variants in *C1QTNF5* cause L-ORD, all of which localize within the globular domain of the protein^4^. The most common mutation, p.Ser163Arg (S163R, c.489C>G), is a founder mutation of Scottish origin^5^, found across the UK, United States, Belgium and the Eastern Mediterranean. A recent study has also identified this mutation in a family without European ancestry from Southeast China^6^.

C1QTNF5 is expressed predominantly by the RPE, where it contributes to retinal homeostasis through multiple mechanisms. Recent studies have identified C1QTNF5 as a ligand for ADIPOR1, indicating a role in lipid metabolism and AMPK activation^7^. Furthermore, C1QTNF5 is secreted laterally and also localizes at the RPE tight junctions of adult mice, suggesting a role in cell adhesion, communication or polarity^8^. Disease-associated variants disrupt protein folding, multimerization, and secretion^2,3,9^, leading to extracellular deposit formation and progressive retinal degeneration^10^. Consistent with patient findings, experimental models expressing *C1QTNF5* S163R variant develop sub-RPE deposits, RPE abnormalities, impaired retinal function, and photoreceptor loss, supporting a dominant disease mechanism and highlighting the RPE as a key therapeutic target ^7–10^.

Although Anti-VEGF injections have been used to treat the later-stage neovascularisation^11,12^, no therapies currently exist that prevent or delay retinal degeneration in L-ORD. Recently, metformin has been found to ameliorate sub-RPE lipid deposition *in vitro*^7^, but this finding has not yet been translated to the clinic. Hence, there is an unmet clinical need to develop sight-saving treatments for L-ORD. Gene replacement strategies have transformed the treatment landscape for recessive retinal diseases^13–15^ but are less suitable for dominant disorders in which expression of the mutant allele contributes directly to pathology. CRISPR-mediated multiplex non-homologous end joining (NHEJ) enables targeted genomic excision through the generation of paired double-strand breaks and has emerged as a powerful approach for gene inactivation in post-mitotic tissues^16–18^. Given the proposed dominant-negative mechanism underlying L-ORD^9^, selective disruption of the mutant allele represents an attractive therapeutic strategy, provided that expression from the remaining wild-type allele is sufficient to maintain RPE function. Hence, we hypothesized that targeting shared benign variants in the mutant *C1QTNF5* allele could be exploited to achieve selective excision of the disease allele and preserve expression from the unaffected allele.

Here, we identify variants shared across L-ORD patients that are exclusive to the mutant allele and suitable for allele-specific CRISPR targeting, and we develop an allele-specific paired guide genome-editing strategy for selective inactivation of mutant *C1QTNF5*. Using patient-derived induced pluripotent stem cells and corresponding iPSC-derived RPE, we demonstrate efficient mutant allele excision and restoration of key disease-associated phenotypes, including barrier integrity and extracellular matrix abnormalities. This work provides further insights into RPE pathophysiology in L-ORD and demonstrates that iPSC-RPE recover their function after mutant allele excision. Overall, allele-specific paired genome editing could be a promising therapeutic approach for L-ORD and provides a framework for treating other autosomal dominant retinal diseases.

## Results

### Clinical phenotyping of three novel C1QTNF5 S163R cases

We present three previously unreported C1QTNF5 S163R heterozygous individuals diagnosed with L-ORD. These patients displayed characteristic clinical features, including macular atrophy and/or sub-retinal deposits (Figure 1). Patient LOR_C10 experienced his first symptoms at age 50, complaining of a bleaching effect. He presented age 57 with scotomas and prolonged dark adaption, with 20/20 in his right eye and 20/16 in his left eye. Near vision was N9 in his right eye and N6 in his left eye. Color vision using Ishihara chart was 9/17 in his right eye and 17/17 in his left eye. By age 60, his right eye had deteriorated to 20/200, and 20/20 in his left eye. OCT and FAF showed more severe disease in the right posterior pole with disruption of the ellipsoid zone and areas of hypo-AF corresponding to patchy areas of atrophy (Figure 1A). Patients GER_1 and GER_2 are siblings of Greek ancestry. Their father and grandmother had experienced progressive vision loss but had never received a formal diagnosis. GER_1 experienced his first symptoms aged 57 and had an almost normal best corrected visual acuity (BCVA) at the first presentation, with a decrease up to 20/125 and 20/30 at the age of 61 years. The diagnosed L-ORD presented as a cone-rod dystrophy, with reduced scotopic and photopic full-field ERG (Figure S1A).

**Figure 1:**
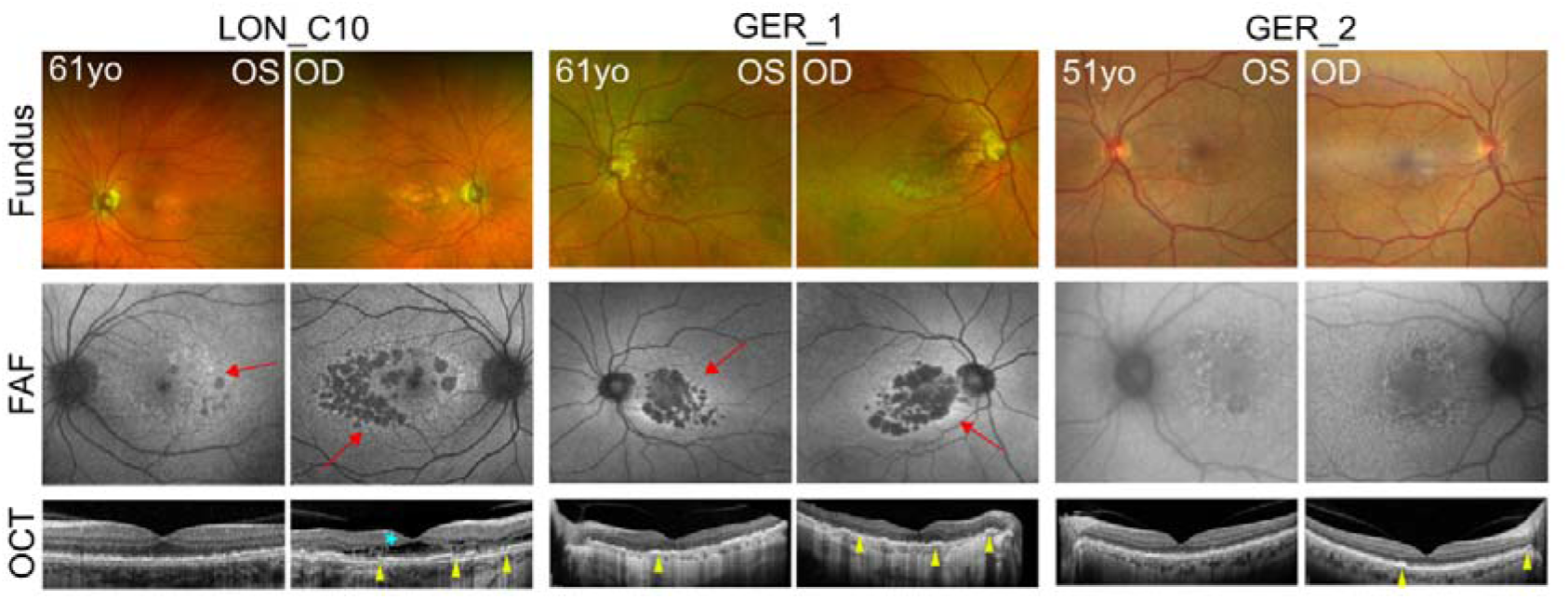
Phenotypic features of L-ORD in three patients. Funduscopies, fundus autofluorescence (FAF) and optical coherence tomography (OCT) images of LON_C10, GER_1 and GER_2 L-ORD patients. Red arrows indicate macular atrophy; yellow arrowheads indicate drusenoids. Blue star indicates the area of atrophy. OS: *Oculus sinister* OD: *Oculus dexter*.

Morphologically, he suffered from progressive atrophic changes of the macular region, represented as loss of photoreceptor outer segment integrity and atrophy of the outer segments on OCT (optical coherence tomography, Figure 1). Along with the reduction of the BCVA, GER_1 also had an increasing central scotoma with otherwise normal visual field borders (Figure S1B). The dark-adapted sensitivity (measured with red and blue stimuli using FST – full-field stimulus threshold) showed normal rod-driven dark-adapted thresholds (Figure S1C). GER_2 experienced symptoms at age 48 years and was evaluated during a single clinical visit at age 51. At that time point, she had normal BCVA (20/20 for both eyes) and only a slight version of the macular cone atrophy visible in the FAF and OCT of her brother (Figure 1A). The visual fields had no absolute central scotoma and normal outer borders and normal rod-driven dark-adapted thresholds (Figure S1D-F).

### Identification of pathogenic allele-specific CRISPR-targetable variants in a L-ORD cohort allows for a semi-personalized genome editing therapeutic approach

In addition to the three novel L-ORD cases, we recruited eleven patients previously reported in the UNI and EDI cohorts^5,19,20^ to identify targetable variants in phase with the S163R pathogenic variant. Long-range amplicon sequencing across the *MFRP-C1QTNF5* bicistron using Oxford Nanopore technologies identified a total of 63 variants and confirmed the presence of the pathogenic *C1QTNF5* S163R variant (11-119,339,574-G>C, rs111033578) across the 14 patients (Figure 2A-C, Figure S2, Table S1). Apart from S163R, none of the detected variants have been previously classified as pathogenic in ClinVar. Two variants, located in non-coding regions upstream of the bicistronic locus (chr11:119,350,680 G>GA, and chr11:119,350,684 A>T) have not been reported in gnomAD, dbSNP or ClinVar databases.

**Figure 2:**
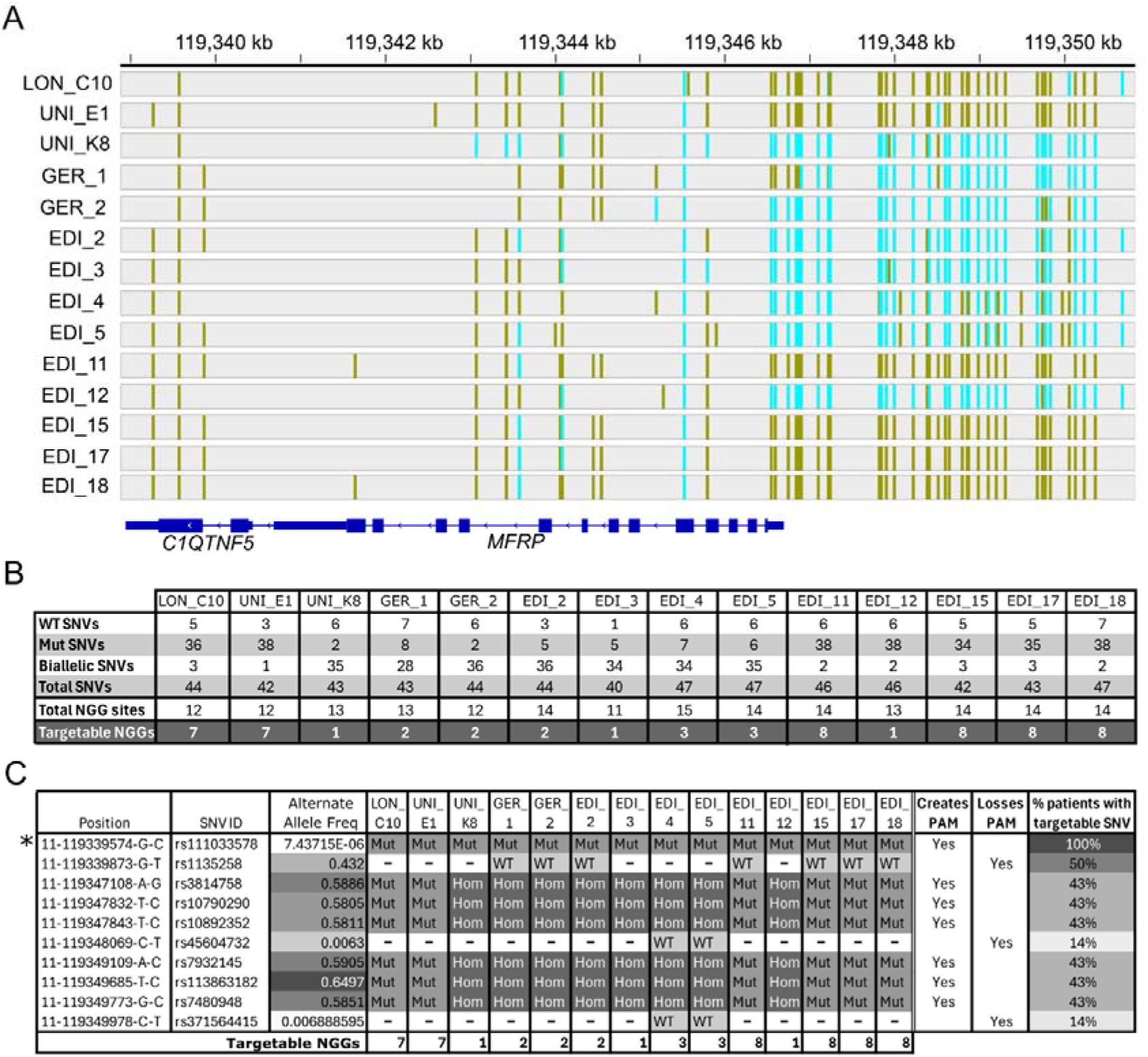
Single nucleotide variant analysis of the L-ORD cohort: **(A)** Integrative Genomics Viewer (IGV) visualization of phased variants across the *C1QTNF5-MFRP* bicistron region (11:119,338,000-11:119,352,000; GRCh38) for the 14-patient L-ORD cohort. Each individual track shows zygosity (bright blue, homozygous; green, heterozygous). **(B)** Summary of detected variants in each patient, including variants identified on the wild-type or mutant allele, biallelic variants, total variants and variants that generate an NGG PAM. **(C)** Targetable variants, their distribution across the cohort, alternate allele frequency in gnomAD dataset and the proportion of patients carrying each variant. Variants are annotated as present on the mutant (Mut) allele only, wild type (WT) allele only, homozygous (Hom), or absent (-). Asterisk marks the pathogenic S163R variant.

We then assessed the suitability of variants as targets for CRISPR editing. Of the 63 variants identified in phase sequencing, 17 were predicted to create or disrupt an SpCas9 NGG protospacer-adjacent motif (PAM) (Figure 2B). Several variants were unsuitable for allele-specific editing in the cohort studied because they occurred on both alleles, created a PAM on the wild-type allele, or disrupted a PAM on the mutant allele of *C1QTNF5*. Consequently, ten variants, including S163R, were compatible with an allele-specific dual guide CRISPR strategy to excise the disease causing *C1QTNF5* allele (Figure 2B and 2C).

From our clinical cohort, 11 of the 14 L-ORD patients (79%) carried at least two targetable variants. Apart from the pathogenic S163R variant, all other targetable variants were either intronic or within non-coding regions upstream of the bicistronic locus encoding *MFRP-C1QTNF5* (Figure 2C). Six variants upstream of *MFRP* (rs3814758, rs1079020, rs10892352, rs7932145, rs113863182 and rs7480948) are in linkage disequilibrium (LD), formed a LD block and could be found in 6/14 (43%) of the patients studied (Figure S3). Aside from the S163R (rs111033578) variant, which is shared across all patients in our cohort, the second most common targetable variant, rs1135258, was present in 50% of patients and mapped to intron 1 of *C1QTNF5*. Variants rs45604732 and rs371564415 were less frequent in the gnomAD reference cohort and the L-ORD cohort studied and showed no evidence of LD. The distribution and linkage of these variants indicate that a small guide RNA library could be used to treat the majority of patients, enabling a personalized editing approach based on each patient’s phased variant profile.

### Paired-guide CRISPR-Cas9 editing preferentially excises the mutant bicistronic locus

To evaluate allele-specific targeting and mutant gene excision, we designed a paired-guide CRISPR/Cas9 approach. gRNA 1 targeted rs111033578, the pathogenic *C1QTNF5* c.489G>C variant itself, which creates an NGG PAM motif on the mutant allele (Figure 3A, B). The second gRNA (gRNA 2) targeted rs10892352, a T>C variant located 2 kb upstream of *MFRP* Exon 1, which was present in 6 out of 14 patients. Together, the two guides were predicted to generate an 8,269 bp genomic excision within the *MFRP-C1QTNF5* bicistron (Figure 3B). This paired-guide CRISPR/Cas9 excision strategy was then tested on two L-ORD patient derived iPSC lines, UCLi023-A and LORCF1-Clone1, derived from the LON-C10 and UNI-E1 patients respectively^7,21^.

**Figure 3:**
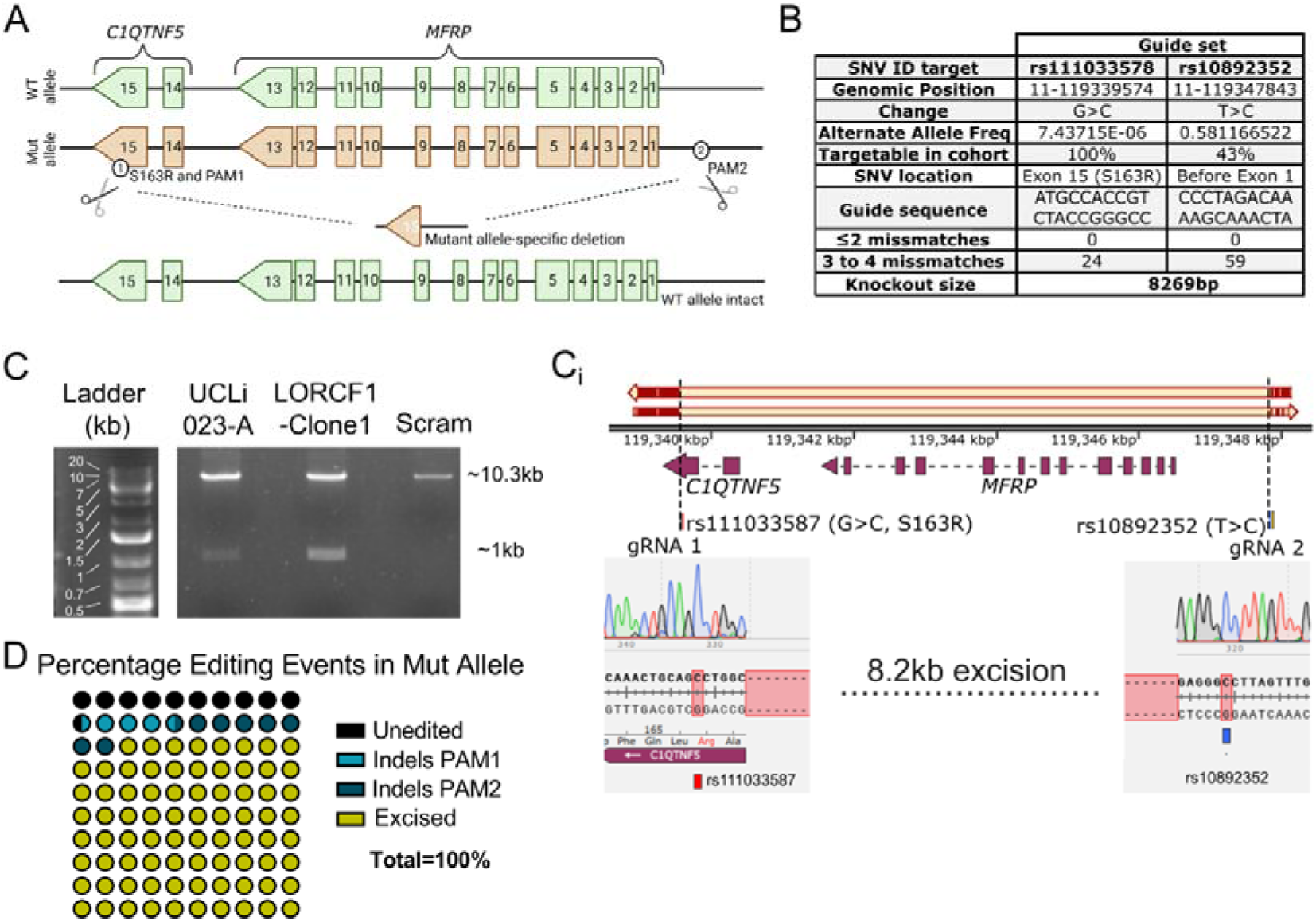
Allele-specific paired editing excises the mutant *MFRP-C1QTNF5* bicistronic locus. **(A)** Schematic representation of the target locus and paired guide editing strategy. **(B)** Detailed summary of the selected mutant allele SNV-specific guides. **(C)** PCR analysis of the edited locus following delivery of the paired SNV specific guides to two patient iPSC lines (*UCLi023-A* and *LORCF1-Clone1*, corresponding to LON_C10 and UNI_E1 patients, respectively). **(Ci)** Snapgene alignment of ∼1 kb PCR product across the edited *C1QTNF5-MFRP* bicistron, with Sanger Sequence chromatograms spanning the deletion junction and CRISPR-Cas9 target sites. **(D)** Distribution of editing outcomes assigned to the mutant allele following long-range PCR and Oxford Nanopore sequencing 4 days post-nucleofection (biological replicates = 4, read depth per sample > 600).

In order to generate a specific excision of the *C1QTNF5* mutant alleles, UCLi023-A and LORCF1-Clone1 iPSCs were nucleofected with a ribonucleoprotein complex containing SpCas9 and gRNAs 1 and 2. PCR amplification of the targeted genomic region detected two amplicons: a large product corresponding to unedited DNA and a smaller product of the expected size following excision at the *C1QTNF5* locus (Figure 3C). Sanger sequencing and alignment of the smaller amplicon confirmed the predicted deletion junction between the targeted PAM sites, supporting successful paired-guide excision at the pathogenic *MFRP-C1QTNF5* locus (Figure 3Ci). We next used long-range PCR followed by Oxford Nanopore sequencing to quantify editing outcomes and assign them to the phased alleles (Figure 3D). When mutant allele events were studied, 78% could be attributed to an 8.2-kb excision and 13% were caused by single guide indel events. In comparison, fewer than 2% of all events analyzed corresponded with 8.2-kb excision events occurring in the wildtype allele (Figure S4A). To assess the effects of mutant allele excision, paired guide edited clones were isolated from the UCLi023-A iPSCs and single clones selected for further functional evaluation. As unintended edits pose a genotoxic risk in therapeutic application, predicted off-target loci for both guides were amplified and assessed for indel formation by Sanger sequencing (Figure S4B-L). No indel events were detected at the off-target loci, supporting the specificity of our paired-guide strategy.

### Novel pigmentation-based enrichment reveals comparable RPE differentiation across control, patient and edited iPSC lines

Directed differentiation of iPSC into RPE was adapted from the Regent *et al.* protocol^22^ (Figure 4A). Instead of performing a semi-automated or manual RPE isolation, cells underwent microfluidic cell sorting with a MACSQuant Tyto instrument. To enable pigmentation-based enrichment, the standard B3 channel was replaced with an “Axial Light Loss (ALL)” module, which measures the attenuation of transmitted light as it passes through individual cells^23^. Because melanin present within the RPE absorbs light, highly pigmented RPE cells exhibit increased ALL signals (Figure 4A). CD90, expressed by mesenchymal stem cells and fibroblast-like populations^24^, was used as a negative selection marker, while CD57, expressed by RPE^25^, was used to further enrich the RPE population (Figure 4A).

**Figure 4:**
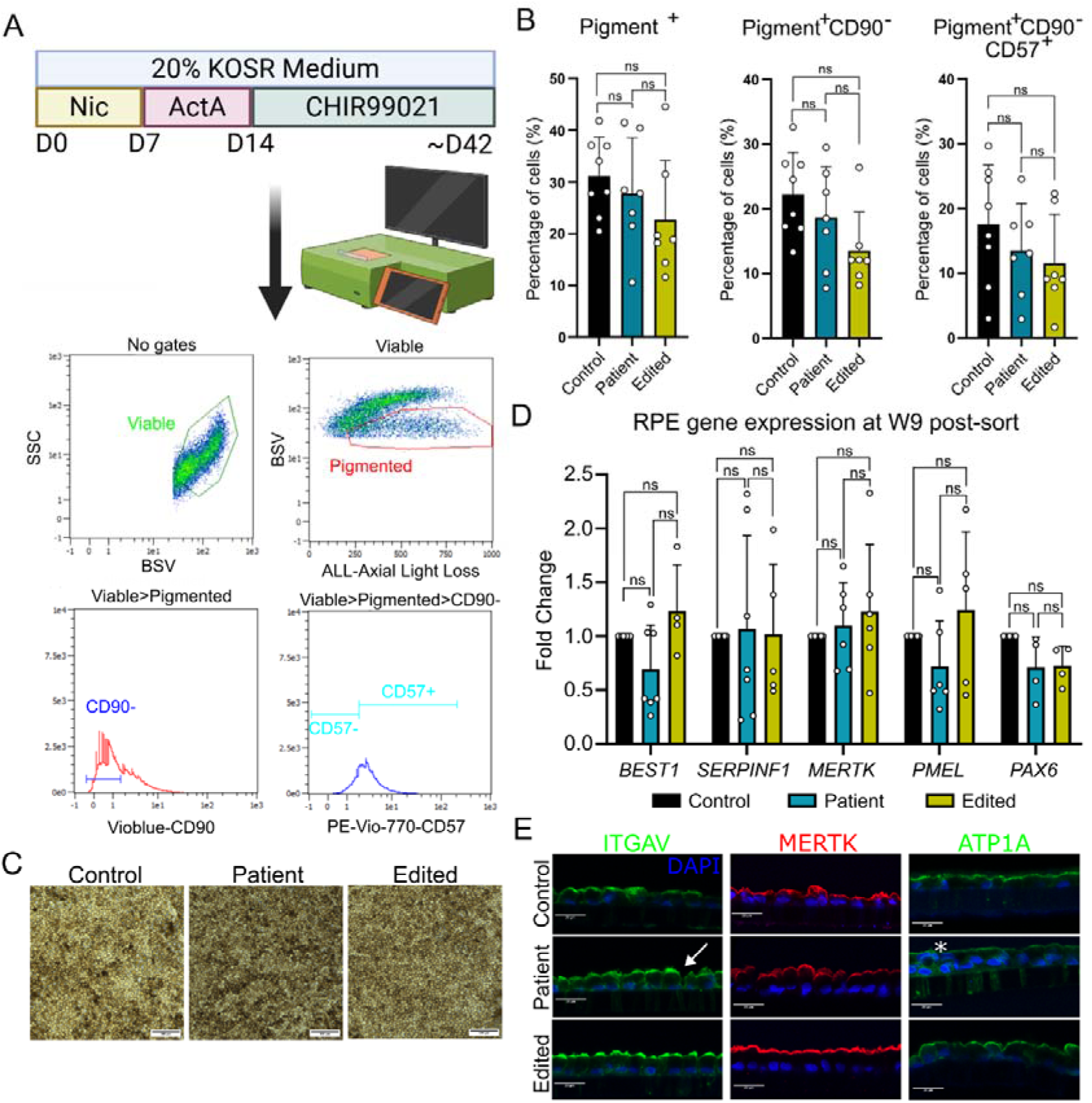
Differentiation, microfluidic sorting and characterization of iPSC-derived RPE. **(A)** Schematic of the iPSC-RPE differentiation protocol and flow cytometry gating strategy used to isolate Pigment^+^CD90^-^CD57^+^cells. **(B)** Quantification of sequentially gated cell populations during iPSC-RPE cell purification. Cells from control, patient and edited cultures were sorted based on the presence of pigment (Pigment^+^), followed by the absence of CD90 (Pigment^+^CD90^-^) and expression of CD57 (Pigment^+^CD90^-^CD57^+^) (n≥7; ns=not significant). **(C)** Representative phase-contrast images of iPSC-RPE monolayers showing pigmentation and cobblestone morphology in control, patient and edited cultures 9 weeks post-cell sorting (scale bars=20μm). **(D)** Relative mRNA expression (2^-ΔΔCt^) of RPE-associated genes (*BEST1*, *SERPINF1*, *MERTK*, *PMEL* and *PAX6*) in monolayers 9 weeks post-sorting (n≥4; ns=not significant). **(E)** Representative longitudinal immunofluorescence images of control, patient and edited iPSC-RPE cultured in transwell inserts and stained for Integrin αV (ITGAV), MERTK and Na+/K+ ATPase (ATP1A), with DAPI (blue) counterstaining (n=3; scale bars=20μm). Arrow indicates a gap in the monolayer of patient RPE cells. Asterisk indicates an area of cell aggregation or multilayering. Data are presented as mean (SD). Each point represents an independent biological replicate. Non-isogenic control, *C1QTNF5^+/+^;* patient, *C1QTNF5^S^*^163^*^R/+^*; edited, *C1QTNF5^-/+^*.

Cell sorting analysis showed no significant differences among cells differentiated from control, patient and edited lines for the sequentially gated populations (Figure 4B). Following sequential sorting of the three groups, Pigment^+^ cells represented 27.0% (SD 10.0%) of total events; Pigment^+^/CD90^−^ cells represented 18.3% (SD 7.5%); and Pigment^+^/CD90^−^/CD57^+^ cells represented 14.3% (SD 8.1%). Consistent with the selective isolation of RPE, representative phase-contrast images at 9 weeks post sort, showed that isolated Pigment^+^/CD90^−^/CD57^+^ cells formed pigmented, cobblestone-like iPSC-RPE monolayers across all three iPSC lines (Figure 4C). To further verify RPE identity, analysis of *BEST1, SERPINF1 (PEDF), MERTK, PMEL* and *PAX6* gene transcription was evaluated in iPSC-RPE monolayers 9 weeks after sorting (Figure 4D). Transcripts for all five genes were detected in control, patient, and edited cultures. There were no statistically significant differences between groups, suggesting there was no effect of the S163R variant or allele-specific CRISPR editing on the expression of this RPE-associated gene panel.

Next, we examined epithelial organization and marker distribution in 9-week-old iPSC-RPE monolayers by immunostaining for integrin αV, MerTK, and Na^+^/K^+^-ATPase (Figure 4E). Control cultures showed comparatively continuous staining across the monolayer. In the representative patient images, Na^+^/K^+^-ATPase signal was observed in intracellular and basal regions in addition to the apical region. Furthermore, we also observed gaps in the monolayer and areas of cell aggregation or multilayering in patient iPSC-RPE transwell cultures (Figure 4E, arrow and asterisk, respectively). Representative images for edited iPSC-RPE cultures showed a more continuous monolayer and a marker-distribution pattern resembling that of the control culture. These qualitative observations are consistent with altered epithelial organization in the patient-derived iPSC-RPE culture.

### Allele-specific excision normalizes C1QTNF5 protein expression and localization in patient-derived iPSC-RPE

Following differentiation into RPE, we investigated whether the patient-derived iPSC-RPE cells recapitulated key molecular features of L-ORD and if allele-specific excision of the mutant *C1QTNF5-MFRP* bicistron corrected these phenotypes. Transcript and protein levels were assessed in control, patient and edited iPSC-derived RPE cells. RT-qPCR analysis revealed no significant difference in *C1QTNF5* transcript levels amongst the three groups (Figure 5A). However, *MFRP* mRNA expression was significantly higher in both patient and edited RPE cells compared to control RPE (Figure 5A). Despite the absence of significant changes at the *C1QTNF5* transcript level, Western blot analysis revealed marked differences in C1QTNF5 protein levels in RPE cells (Figure 5B and Bi). There was a significant increase of the 25 kDa C1QTNF5 species in patient iPSC-derived RPE relative to control and edited cells. An approximately 12.5 kDa species was detected at comparable levels in all three groups. Additional immunoreactive species between approximately 15 and 20 kDa were observed in untreated patient-derived RPE but not in the control or edited samples. The total C1QTNF5 abundance was quantified and found to be approximately two-fold higher in patient iPSC-RPE compared to control and edited cells. Importantly, allele-specific genome editing reduced total C1QTNF5 protein expression to levels indistinguishable from controls, suggesting effective restoration of C1QTNF5 protein homeostasis within the RPE (Figure 5B, Bi).

**Figure 5:**
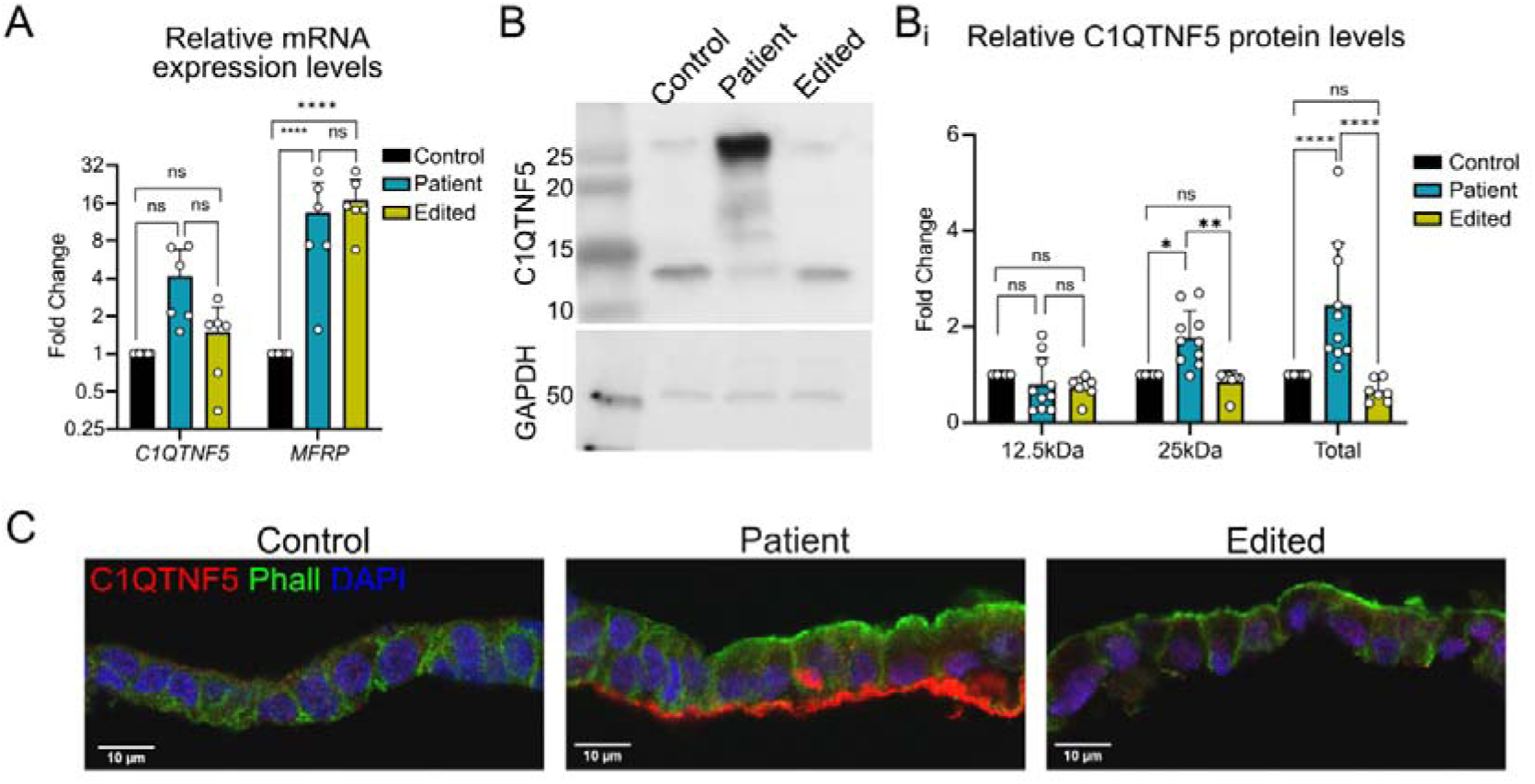
Analysis *of* C1QTNF5 expression in iPSC-derived RPE. **(A)** Relative mRNA expression levels (2^-ΔΔCt^) of *C1QTNF*5 and *MFRP* measured in control, patient and edited iPSC-RPE, using *GAPDH* as endogenous control (n≥6; ns=not significant, ***p=0.0007, ****p<0.0001). **(B)** Representative immunoblot showing C1QTNF5-immunoreactive protein species in control, patient and edited iPSC-RPE cell lysates, with GAPDH used as loading control. (**B_i_)** Quantification of the 12.5 kDa and 25 kDa C1QTNF5 species, and total C1QTNF5 signal (n ≥ 6; ns= not significant, *p=0.0189, **p=0.0064, ****p<0.0001) **(C)** Representative immunofluorescence images of control, patient and edited iPSC-RPE stained for C1QTNF5 (Red), phalloidin-labelled F-actin (Green) and DAPI-labelled nuclei (blue). Data are presented as mean (SD) fold-change relative to control. (scale bars = 10 μm).

We next examined C1QTNF5 distribution in iPSC-RPE monolayer sections by immunofluorescence microscopy (Figure 5C). Control iPSC-RPE displayed relatively low cytosolic C1QTNF5 staining, whereas untreated patient cells exhibited pronounced C1QTNF5 accumulation, particularly along the basal region of the epithelial monolayer, recapitulating observations from other studies. Edited iPSC-RPE showed a staining pattern similar to that observed in control cells, with less prominent signal along the basal region. These qualitative observations suggest that allele-specific excision ameliorates the abnormal C1QTNF5 basal membrane accumulation observed in the patient iPSC-RPE cultures and align with Western-blot observations indicating increased C1QTNF5 levels in patient cells, which is reduced following editing.

### Gene editing partially corrects disease-associated transcriptional alterations

To determine the impact of allele-specific *C1QTNF5* excision on the disease-associated transcriptional programme in RPE, we used bulk RNA sequencing on control, patient, and edited iPSC-RPE samples (Figure S5A-C). Following quality control assessment for technical batch effects (Figure S5D-E), UMAP of the processed data showed substantial transcriptomic differences between patient and control samples, with edited iPSC-RPE samples clustered between them (Figure 6A). To explore the biological mechanisms behind the partial restoration of the transcriptional state after editing, we ran a series of gene set enrichment analyses (GSEA). GSEA of broad-level biological hallmarks^26^ identified a disease-associated transcriptomic profile (Figure S6A). Patient iPSC-RPE exhibited upregulation of transcripts linked to epithelial–mesenchymal (EMT) transition, EMT associated TNFα signaling via NF-κB, and p53 signaling, whereas markers of Kras activity and myogenic and cell cycle programmes were downregulated (Figure 6B). This disease-associated profile was partially recovered in gene-edited samples, where EMT, myogenesis, DNA repair hallmarks, and Kras and p53 signaling markers shifted their activity levels away from the patient iPSC-RPE phenotype (Figure 6C). GSEA of transcription factors and their regulatory networks identified reduction of cell stress marker, *MEF2C* and the RPE-relevant metabolic co-regulator, *PPARGC1A*^49^, in patient cells (Figure S5B, D). In edited iPSC-RPE, the disease-associated transcriptional programme shifted towards that of control cells, with increased expression of *MEF2C* and the RPE visual cycle gene *RPE65*^27^ (Figure S5C, E). Similarly, the enrichment of mitotic spindle and G2M checkpoint hallmarks observed in patient cells was not present in control or in patient cells after editing (Figure 6B, C), which could indicate a line-specific transcriptomic profile or a partial correction of the transcriptional programme.

**Figure 6:**
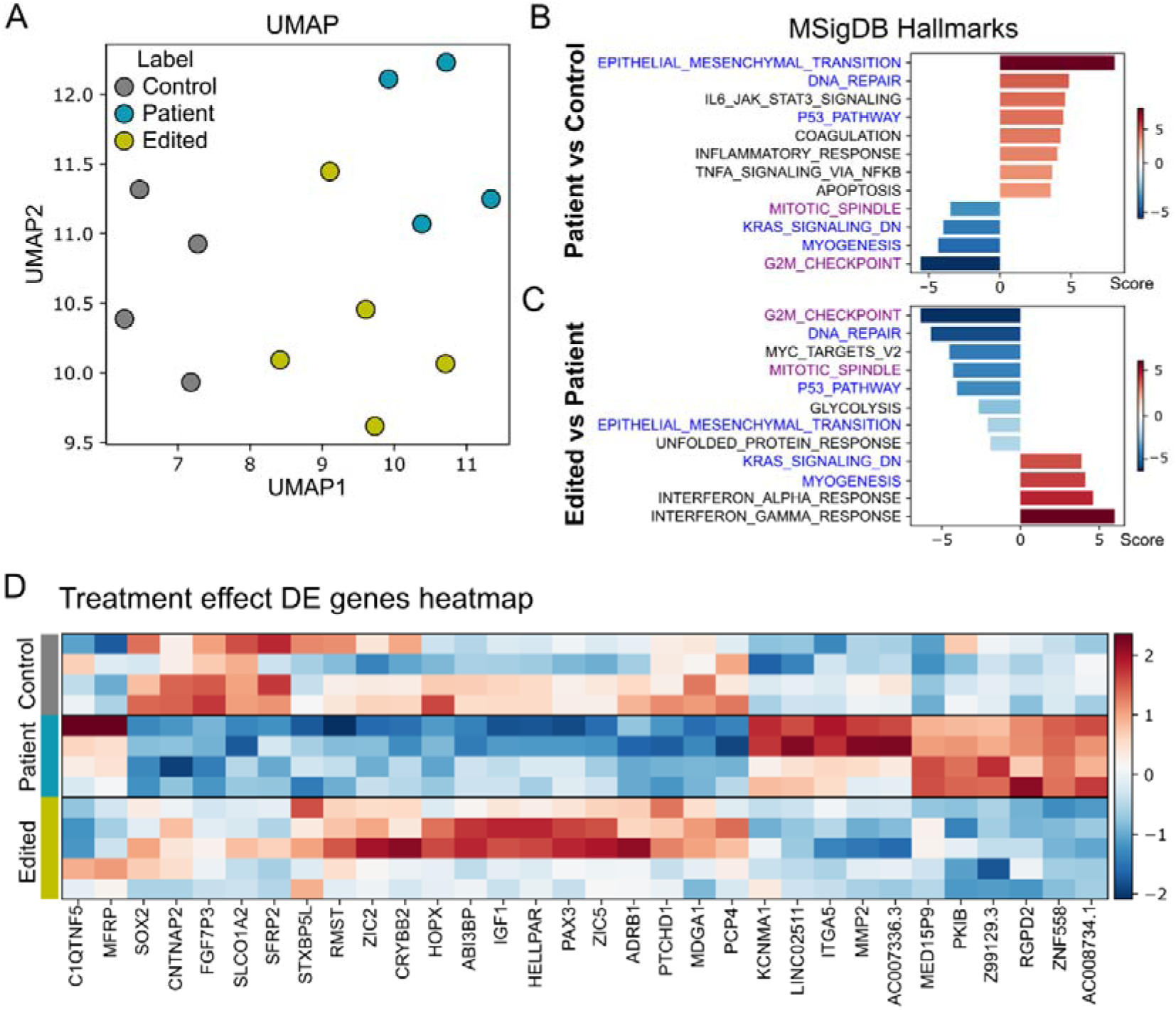
RNA-seq analysis of Control, Patient and Edited iPSC-derived RPE. **(A)** UMAP of global transcriptomic profiles demonstrating segregation of control, patient, and edited iPSC-RPE samples. **(B)** Gene set enrichment analysis (GSEA) of MSigDB hallmark genes comparing patient versus healthy control samples, and **(C)** edited versus patient samples. Disease-associated hallmarks recovered after gene-editing have been annotated using blue text; purple text denotes those whose expression did not recover. **(D)** Treatment effect gene expression heatmap depicting differentially expressed genes belonging to gene ontology terms found to be altered in patient samples and restored upon gene-editing. Genes have been grouped based on their expression using hierarchical clustering. Heatmap showing differentially expressed genes based on the editing effects.

We then sought to determine finer level biological mechanisms associated with treatment effect through a GSEA of gene ontology (GO) terms. A total of six significant GO terms were found when comparing patient versus control and edited samples (FDR q-val<0.1), with Sensory Organ Development (GO:0007423), Endodermal Cell Differentiation (GO:0035987), and Muscle Contraction (GO:0006936) showing the largest number of matching genes (Table S2). Treatment effect genes belonging to the significant GO terms were then defined as differentially expressed genes (P_adj_ < 0.2) and used to construct a gene expression heatmap (Figure 6D). Amongst other transcriptional changes, the expression of genes associated with enhanced RPE migration, such as *ITGA5 and MMP2*^29,31^, were upregulated in patient versus control and edited iPSC-RPE samples. Other genes, including the RPE-protective *IGF1*^33^, were significantly downregulated in patient samples and recovered after editing (Figure 6D). Gene editing targets *C1QTNF5* and *MFRP* presented with higher expression levels in patient samples when compared to edited and control samples. Collectively, these data indicate that gene editing promotes substantial correction of disease-associated transcriptional dysregulation and partially restores biological terms linked to normal cellular, epithelial and RPE function.

### Allele-specific editing partially corrects functional abnormalities associated with L-ORD

To determine whether patient-derived iPSC-RPE displayed any disease-associated structural and functional abnormalities, and whether these phenotypes were modified by allele-specific excision, we assessed cellular ultrastructure, lipid storage and epithelial barrier function in control, patient and edited iPSC-RPE cultures (Figure 7). Transmission electron microscopy revealed remodeling of the basal compartment in patient iPSC-RPE, with mean thickness increasing from 0.38 (SD 0.27) μm in control cells to 0.60 (SD 0.31) μm in patient cells (Figure 7A-B and Figure S7). Edited iPSC-RPE had significantly reduced basal compartment thickness of 0.33 (SD 0.16) μm compared to patient cells. These findings indicate that *C1QTNF5* inactivation through allele-specific editing can lead to the correction of RPE basal deposition and thickening, both pathological hallmarks of L-ORD. Collagen IV, a component of the RPE basal lamina^26^, has previously been reported to accumulate in L-ORD iPSC-derived RPE^7^. Consistent with this observation, patient iPSC-RPE cultures showed increased basal collagen IV staining relative to control (Figure 7C). In comparison, edited cultures showed an amelioration in basal collagen IV accumulation, indicative of restoration of RPE physiology.

**Figure 7:**
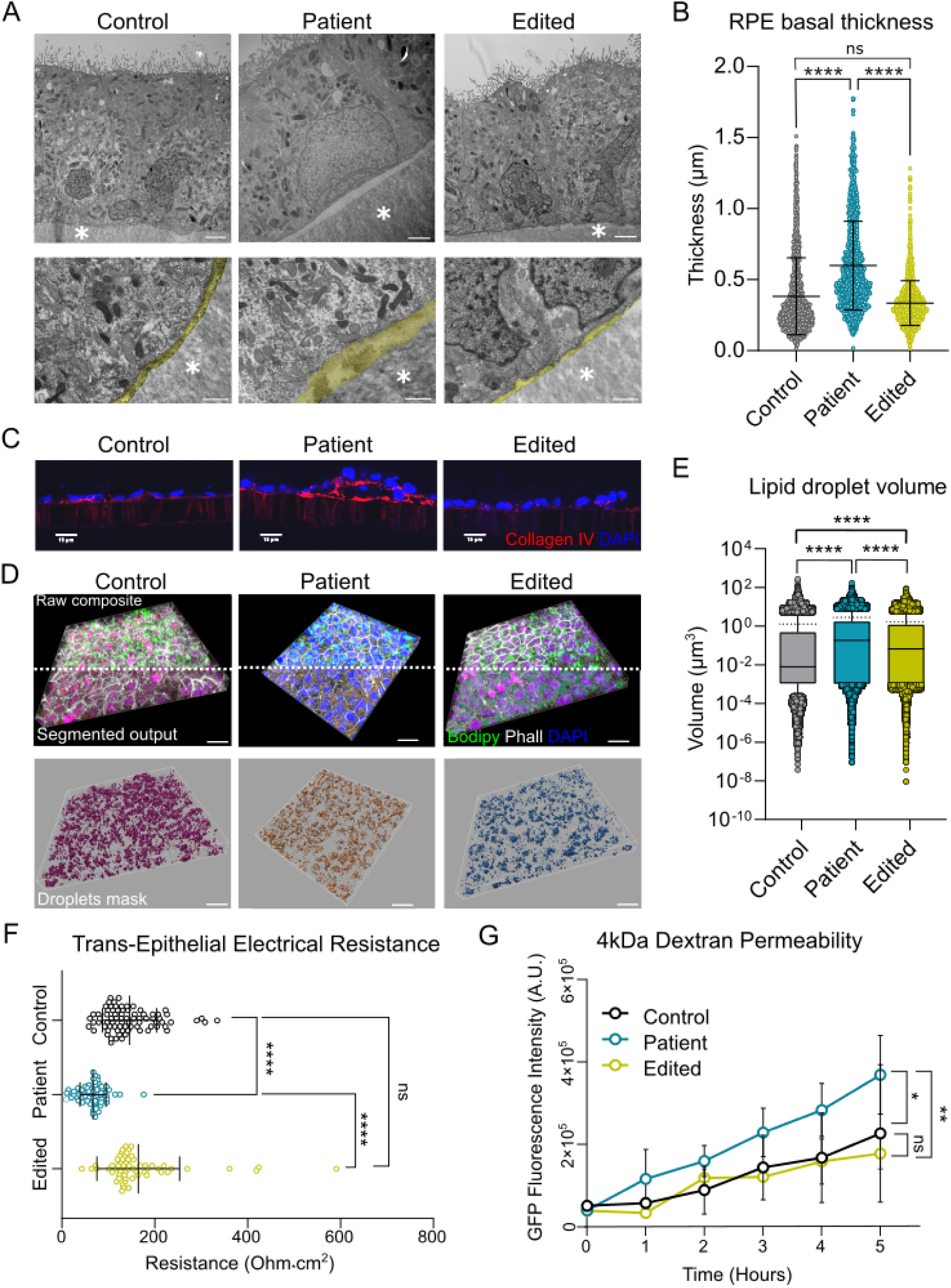
Analysis of basal ultrastructure, lipid droplet burden, and barrier function across control, patient and edited iPSC-derived RPE. (A) Representative TEM images of control, patient and edited iPSC-RPE cultures. Upper panels show representative cross-sections of the RPE monolayer (scale bars=2μm); lower panels show representative images of the basal compartment, with quantified region highlighted in yellow (N=3, n≥4; scale bars=1 μm; white asterisks indicate transwell position) **(B)** Quantification of basal compartment thickness for control, patient and edited iPSC-RPE monolayers (N=3, n≥4 images per group, with >20 basal cross-section measurements per image. ****p<0.0001, ns=not significant). **(C)** Representative immunofluorescence images of control, patient and edited RPE cultured on transwell inserts and stained for Collagen IV (red) and DAPI (blue) (N=3, scale bars=15 μm). **(D)** Representative fluorescence images of control, patient and edited RPE stained with BODIPY (green), Phalloidin (white) and DAPI (blue), together with the image-processing workflow and segmented BODIPY droplet (N=3, n≥3 images per group, scale bars=20 μm). **(E)** Quantification of segmented lipid droplet volume within cells (N=3, n≥3 images per group, with over 5500 particles analyzed per image. Data are shown as the median and 5-95th percentiles; the dotted line indicates the mean. ****p<0.0001). **(F)** Transepithelial electrical resistance (TEER) of iPSC-RPE monolayers from 8 weeks in culture onwards. Control, n = 78 measurements; patient, n = 67; edited, n = 60, each derived from six biological replicates. ****p<0.0001 **(G)** Time-course analysis of 4 kDa dextran permeability in control, patient and edited RPE (N=3, n=2; *p=0.0146; **p=0.0019). N= independent biological replicates n=technical replicates.

In L-ORD patients, the appearance of lipid rich sub-RPE deposits^28,30^ implicates C1QTNF5 S163R in dysregulation of lipid transport and metabolism^7^. We therefore examined intracellular neutral lipid accumulation in iPSC-RPE using BODIPY staining and segmented BODIPY-positive lipid droplet analysis using Imaris (Figure 7D, E). Patient iPSC-RPE cells exhibited a 22-fold increase in median lipid droplet volume compared to controls (0.2 μm^3^ vs 0.0087 μm^3^, respectively) as shown by quantitative analysis (Figure 7D). Edited iPSC-RPE showed an intermediate volume of 0.072 μm³ that was significantly lower than patient levels but remained elevated compared to controls. The control line contained a higher number of lipid droplets than the patient line, whereas droplet number counts did not differ significantly between control and edited cultures (Figure S7A). Total segmented lipid droplet volume per image and lipid droplet volume normalized to cell number did not differ between groups (Figure S7B-C). Together, these results indicate a shift towards larger, less numerous lipid droplets in patient iPSC-RPE, with an intermediate droplet-size following editing. These results support previous literature on lipid dysregulation in L-ORD^7^, which is partially recovered upon allele-specific *MFRP-C1QTNF5* inactivation.

iPSC-RPE cultures derived from patients displayed morphological changes compared to control cells, including loss of cells, indicated by gaps in the monolayer, areas of cell aggregation (Figure 4E and 7C) and increased basal thickness and collagen IV deposition (Figure 7A–C). Hallmark gene-set enrichment analysis further identified an increased epithelial-to-mesenchymal transition signature in patient iPSC-RPE relative to control cells, which decreased following editing (Figure 6C). To determine whether these indicators of structural abnormalities are associated with compromised RPE barrier function, we assessed Trans-Epithelial Electrical Resistance (TEER) and Dextran flux in cells (Figure 7F, G). Whilst patient iPSC-RPE exhibited TEER values of 66.75 (SD 28.06) Ω·cm², control and edited iPSC-RPE had significantly higher TEER values of 145.7 (SD 58.22) Ω·cm² and 164.5 (SD 89.16) Ω·cm², respectively, consistent with impaired epithelial barrier formation or maintenance in L-ORD iPSC-RPE and recovery following editing (Figure 6F). Consistent with reduced a transepithelial resistance, 4 kDa dextran permeability was significantly higher and more rapid in patient-derived iPSC-RPE cultures compared to control and edited cultures (Figure 6G), indicating greater paracellular flux. The reduced cellular functions observed in patient cells align with the morphological defects observed by TEM and immunofluorescence, and with transcriptional changes observed in the RNA-seq studies. Together these results demonstrate that allele-specific deletion of the *C1QTNF5* S163R allele improves multiple facets of RPE identity and behavior to near-control levels, reversing the morphological, transcriptional and function defects caused by the mutation.

## Discussion

Autosomal dominant diseases present a particular challenge for gene therapies because disease pathology is frequently driven by expression of a mutant protein (gain of function) rather than loss of gene function (haploinsufficiency). This is the case for L-ORD, where pathogenic *C1QTNF5* variants affect the globular C1q domain and alter protein assembly, secretion and lipid homeostasis^9,32,34,35^. These observations support a toxic gain-of-function mechanism and provide a strong rationale for therapeutic strategies that selectively eliminate the mutant allele. Building on the generation of L-ORD patient-derived iPSC lines^7,36^, this study addresses two central challenges in developing a dominant allele targeting treatment for L-ORD. First, we distinguish the pathogenic chromosome from its wild-type counterpart to identify unique CRISRPR SpCas9 PAM sites for allele-specific excision. Second, we determine whether expression from a single intact *C1QTNF5-MFRP* allele is sufficient to maintain key features of RPE homeostasis.

Previous allele-specific editing strategies have exploited heterozygous variants located within guide RNA protospacers or variants that generate novel PAM sites^18,37–39^. Building upon these strategies, we directly phased the *MFRP-C1QTNF5* locus in 14 individuals with L-ORD using a long-range sequencing approach and identified shared allele-specific single nucleotide variants that create or disrupt SpCas9 PAM sites. This approach revealed a targetable LD block common in the L-ORD cohort studied, together with several additional PAM-modifying variants distributed across the locus, including the pathogenic p.S163R variant itself. These findings suggest that a relatively small guide RNA library could provide therapeutic coverage across multiple L-ORD families, with only a single guide requiring patient-specific selection according to the variants present, which could be easily determined using by phase sequencing patient DNA. Although L-ORD remains an ultra-rare disorder, our analysis identified shared targetable variants across individuals from several countries, providing a strong foundation to define these L-ORD guide libraries, an approach that could reshape the therapeutic landscape for this disease. A recent report of the S163R *C1QTNF5* variant in a Southeast Asian family without known European ancestry further highlights the need for larger international studies to define genetic diversity and estimate the global therapeutic coverage in patients diagnosed with L-ORD^6^.

Allele-specific excision of the mutant *C1QTNF5* was achieved through targeting the patient mutation and a non-coding region upstream of *MFRP* (Figure 3). Consequently, this strategy results in the inactivation of *C1QTNF5* and the adjacent *MFRP* gene on the mutant allele. *MFRP*-associated disease has predominantly been reported in individuals carrying autosomal recessive pathogenic variants, including multiple predicted null alleles, whereas heterozygous carriers are generally unaffected^45,47^. We therefore hypothesized that disruption of a single *MFRP* allele would be tolerated in RPE cells and would not substantially impair cellular function. Consistent with this interpretation, edited iPSC-RPE maintained epithelial identity and demonstrated recovery of multiple disease-associated phenotypes. Interestingly, both patient and edited RPE exhibited elevated *MFRP* transcript expression, relative to control. Given that *MFRP* and *C1QTNF5* can be expressed as a bicistronic transcript^40^ and through independent expression regulation^41,42^, these observations may reflect altered regulation of the shared transcript in the case of patient iPSC-RPE and a compensatory transcriptional response to allele-specific excision in the edited line. However, the mechanisms underlying these changes remain to be determined.

Paired guide delivery led to preferential excision of the ∼8.3kb *MFRP-C1QTNF5* intersequence. However, 9.3% of events resulted in indel formation at the target loci. In a therapeutic setting, targeting the exonic S163R variant could therefore give rise to unintended deleterious alleles, underscoring the need for further optimization of dual-guide delivery and editing conditions to minimize indel generation and maximize precise excision efficiency, or a need for discovering further targetable variants downstream of *C1QTNF5*. We also observed a minor percentage of editing events occurring on the wild type allele (Fig. S3). However, both rs10892352 and S163R, which generate the PAMs required for cleavage by the respective guides, are restricted to the mutant haplotype. Hence, these low-frequency reads may have resulted from PCR-mediated template switching, ONT sequencing or base-calling errors, or misassignment of deletion-spanning reads.

The discordance between relatively stable *C1QTNF5* transcript abundance and markedly altered C1QTNF5 protein species indicates that the S163R phenotype is likely controlled at the post-transcriptional level (Figure 5). This is consistent with previous evidence showing that disease-associated C1QTNF5 variants perturb protein folding, oligomerization, secretion and extracellular turnover^9,32,43^. C1QTNF5 is also an interactor and substrate of the extracellular serine protease HTRA1^44^. Chekuri et al. reported that wild-type C1QTNF5 stimulates HTRA1 protease activity and is itself cleaved by HTRA1, whereas recombinant S163R C1QTNF5 is resistant to this cleavage. In the corresponding knock-in mouse model, C1qtnf5, HtrA1 and extracellular-matrix proteins accumulated within the Bruch’s membrane and choroid^44^. These findings raise the possibility that the ∼12.5 kDa C1QTNF5-immunoreactive species detected across the cultures represent proteolytic products. The additional species preferentially detected in patient iPSC-RPE may reflect altered processing or turnover of mutant C1QTNF5 protein. Although the identity of these species remains unknown, restoration of the overall C1QTNF5 protein following allele-specific editing suggests that the remaining wild-type allele may be sufficient to re-establish a more normal pattern of C1QTNF5 processing or turnover.

Transcriptomic profiling provided further insight into the downstream cellular consequences of mutant C1QTNF5 expression. EMT and EMT-associated pathways emerged as key upregulated biological programmes in patient-derived iPSC-RPE relative to control (Figure 6). Although RPE thinning, cell loss, altered polarity and extracellular matrix abnormalities have been described in models expressing pathogenic C1QTNF5 variants^9,34^, previous studies have only reported an EMT-associated transcriptional programme change in L-ORD iPSC-RPE following repeated exposure to photoreceptor outer segments^19^. These findings suggest that loss of RPE identity associated with mutant C1QTNF5 may be context dependent and influenced by factors including cell differentiation and culture conditions, metabolic challenge, culture maturity and genetic background.

Importantly, the EMT signature identified in the present study was accompanied by enrichment of myofibril- and contractility-associated gene sets. These pathways likely reflect broader cytoskeletal and actomyosin remodeling, processes that are closely linked to epithelial plasticity, cell-matrix interactions and changes in barrier function^46,48^. Furthermore, the L-ORD iPSC-RPE transcriptional signature also showed downregulation of *PPARGC1A*, a protein associated with decreased lipid deposition in RPE^49^. These interpretations are supported by the accompanying structural phenotype observed in patient-derived iPSC-RPE, including increased C1QTNF5 and collagen IV deposition at the basement membrane, thickening of the basal compartment, altered lipid-droplet morphology and reduced barrier integrity. Collectively, these findings support a model in which mutant C1QTNF5 disrupts extracellular matrix homeostasis and basal RPE architecture, promoting a disease-associated cellular state characterized by impaired epithelial stability and altered metabolic function. The attenuation of EMT- and contractility-associated transcriptional programmes following allele-specific editing, together with the recovery of basal ultrastructure and barrier function, suggests a coordinated restoration of RPE homeostasis rather than correction of an isolated molecular defect.

While these findings provide proof-of-concept for allele-specific CRISPR-mediated excision as a potential therapeutic strategy for L-ORD, several aspects of the experimental system warrant further investigation to strengthen evidence of efficacy and establish the translational potential of this approach. Although findings were reproducible across biological replicates and independent differentiations, additional clones and iPSC lines would help establish confidence in functional rescue and would account for variability between iPSC lines. The use of a non-isogenic control iPSCs also limits the attribution of observed differences specifically to the pathogenic variant. Repeating experiments using isogenic controls, alongside deletion of the dominant allele in WT RPE cells, would help distinguish mutation specific effects from those associated with reduced gene dose. The consequences of editing-associated indels at the target locus should also be examined, particularly those that could affect the *C1QTNF5* coding sequence and impact on gene expression and protein function. Further validation of transcriptomic findings at the protein levels, including intracellular and secreted C1QTNF5, would also provide additional insight into the disease mechanisms, and the molecular effects and the safety profile of this editing strategy. The second targetable PAM site selected is in a non-coding region upstream of *MFRP*. As discussed previously, deletion of one copy of *MFRP* is unlikely to have detrimental effects, as the gene appears to be haplosufficient^45,47,50^. Nevertheless, future studies could investigate targeting the rs113528 variant, located within intron 1 of *C1QTNF5*, in the suitable patient subset, thereby avoiding *MFRP* excision. Additional studies in patients exploring other targetable PAM sites of the pathogenic allele could also be performed to test how the strategy could be adapted to the genetic background of individual patients with L-ORD.

Overall, allele-specific paired guide gene editing consistently shifted the transcriptomic profile, ultrastructural and functional properties of iPSC-derived RPE cells toward those observed in control cells, supporting the robustness of the observed rescue phenotype. An important implication of these findings is that expression from a single intact *C1QTNF5-MFRP* allele appears sufficient to maintain key aspects of RPE structure and function *in vitro*. Whether comparable rescue can be achieved in aged retinal tissue remains unknown, as advanced disease is characterized by accumulated sub-RPE deposits and progressive RPE and photoreceptor degeneration that may be less amenable to reversal. Nevertheless, the late onset and slow progression of L-ORD provide a broad therapeutic window during which reduction of mutant C1QTNF5 levels could delay or prevent irreversible degeneration of the RPE and the subsequent photoreceptor loss^4^.

In conclusion, this work demonstrates that phased genetic variation can be harnessed to selectively remove the dominant allele in L-ORD while preserving the unaffected allele and restoring multiple aspects of RPE homeostasis. The coordinated improvement in C1QTNF5 protein expression, basal architecture, epithelial identity, and barrier function supports mutant-allele inactivation as a promising therapeutic approach for L-ORD. More broadly, these findings illustrate the potential of phased sequencing to identify shared, PAM-generating single nucleotide variants across the patient population; and of allele-specific genome editing as a scalable approach for treating dominant retinal disorders that are poorly suited to conventional gene augmentation. Future translational studies will require optimization of delivery vectors, validation in mature RPE and *in vivo* models, and comprehensive assessment of long-term efficacy and safety, but the present results establish a strong foundation for the development of allele-specific therapies for L-ORD.

## Materials and Methods

### Ethics statement

Informed consent was obtained from patients, and all procedures adhered to the tenets of the Declaration of Helsinki. Blood or saliva samples were taken from patients diagnosed with L-ORD with ethical approval from the Lothian Research Ethics Committee (reference 1702/95/4/192)^9^. Fibroblast samples used to generate iPSC were obtained with consent from patients at Moorfields Eye Hospital (London, UK) and reprogrammed as previously described. Research involving human cell lines was performed under NHS research ethics committee approval (12/LO-0489)^36^.

### DNA extractions, long-range PCR and Oxford Nanopore Sequencing

Genomic DNA from patient samples^5^ or cultured cells was extracted using the DNeasy Blood and Tissue kit (Qiagen, #69504), according to the manufacturer’s instructions. *C1QTNF5* genomic amplicons of approximately 11.4, 8.9, or 3.9 kb were PCR amplified from 150 ng of genomic DNA using Ex Premier DNA polymerase (Takara, #RR370S) and 0.3 μM of gene specific primers (Table S3) in 50 μl reactions. PCR cycle conditions consisted of an initial denaturation at 94°C for 1 min, followed by 30 cycles of 98°C for 10 s and 68°C for 7 min 30 s. Amplicon integrity was confirmed by agarose gel electrophoresis. Amplicons were prepared for Oxford Nanopore sequencing using the Native Barcoding Expansion Kit (EXP-NBD114.24) and Ligation Sequencing Kit (SQK-LSK114) according to the manufacturer’s protocols. Briefly, PCR products were purified using AMPure XP beads (Beckman Coulter #A63880) and subsequently underwent end-repair/dA-tailing, native barcode ligation, equimolar pooling, and sequencing adapter ligation before loading onto R10.4.1 Flongle flow cells. Samples were sequenced until a minimum reading depth of over 600 reads was achieved using a MinION Mk1C system. Sequencing and barcode demultiplexing were performed using MinKNOW software.

### Genomic alignment, variant calling and contig phasing

Oxford Nanopore sequencing reads were aligned to the human GRCh38 reference genome using the EPI2ME wf-alignment Nextflow workflow (v1.2.3, Oxford Nanopore Technologies). The workflow uses minimap2 for read alignment and generates coordinate-sorted, indexed BAM files for downstream analysis. Germline small variant calling was performed on chromosome 11 using Clair3^51^ (v1.2.0) with 12 CPU threads and r1041_e82_400bps_sup_v520 model. Variant calling at contig termini and long-indel calling were enabled. Variants with quality scores greater than 10 were annotated. WhatsHap^52^ was used for intermediate and final read-based haplotype phasing, and the final alignment file was haplotagged according to the inferred haplotypes. Haplotagged .bam files were visualized using IGV software^53^. ClinVar^54^ (https://www.ncbi.nlm.nih.gov/clinvar) and gnomAD^55^ (https://gnomad.broadinstitute.org/) were used to annotate somatic classification and alternate allele frequencies for each passed (Quality Control > 10) variant found. Finally, the LDmatrix tool^56^ on NIH LDLink website (https://ldlink.nih.gov/ldmatrix) was used to study linkage disequilibrium amongst targetable variants.

### iPSC origin and maintenance

iPSC lines used in this study, including control (BJ) and patient cells carrying the *C1QTNF5* c.489C>G (p.S163R) mutation (UCLi023-A and LORCF1-Clone1) have been characterized previously^7,21,57,58^. iPSCs were cultured on Matrigel (Corning, #CLS354277)-coated plates in mTeSR1 (StemCell Technologies, #85850) at 37°C, 5% CO_2_. Culture medium was replaced daily. Cells were passaged at 80% confluency using EDTA 0.02% solution (Sigma-Aldrich, #E8008).

### RNP transfection and isolation of clonal edited lines

Ribonucleoprotein (RNP) complexes containing two guide RNAs targeting the rs111033578 and rs10892352 variants (Figure 3B) were assembled by mixing 20 pmol of SpCas9 recombinant protein (SyntheGO, #R20SPCAS9HC) with 90 pmol of each sgRNA (SyntheGO, Figure 2B) in 20 μl of P3 Primary Cell Nucleofector solution (Lonza, #V4XP-3032), followed by incubation for 10 min at room temperature (RT). iPSCs at 80% confluence were dissociated with TrypLE Express (Fisher Scientific, #10718463) to obtain a single-cell suspension. For transfection, 2.0 x 10^5^ cells were resuspended in the pre-assembled RNP mix and electroporated in a Lonza 4D-Nucleofector® X System using the P3 Primary Cell X Kit S (Lonza) with pulse code CA137. Two nucleofections were performed per iPSC line. iPSCs were recovered in pre-warmed mTeSR™1 containing 5 μM Y-27632 (TOCRIS, #1254), seeded onto Matrigel-coated 12-well plates and incubated at 37°C in 5% CO_2_. After 24 hours, medium was replaced with mTeSR™1. At 3-4 days post-nucleofection iPSC were harvested for passaging. Half the cell suspension was collected for genomic DNA extraction and sequencing to confirm editing in the cell population, while the remaining cells were seeded in a 10 cm^2^ dish at a 100 cell/cm^2^ density for further culture and manual clone picking. Individual colonies were transferred into 24-well plates and cultured until 80% confluency. DNA was extracted from individual clones and subjected to long-range PCR and Sanger sequencing, as described below, to identify clones with haplotype-specific *C1QTNF5* excision. Successfully edited clones, with no indels in the wildtype allele and the ∼8.2kb knockout in the mutant allele, were expanded, cryopreserved, and analyzed for off-target editing.

### Haplotype-specific editing analysis

To confirm editing at the *MFRP-C1QTNF5* locus, gDNA was PCR amplified using primers flanking the planned excision site with the long-range PCR protocol. PCR amplicons were visualized on a 1% agarose gel to confirm presence/absence of the unedited (9.3 kb) and edited (∼1 kb) amplicon corresponding to the excision of 8,269 bp within the locus. DNA bands were extracted using the Monarch Spin DNA Gel Extraction kit (Biolabs, #T1120S), Sanger sequenced (Source BioScience) and visualized using Snapgene software (www.snapgene.com).

To identify allele-specific editing, amplicons were sequenced using previously described Oxford Nanopore sequencing. Reads were aligned to GRCh38 reference and haplotagging used to study and quantify unedited and indel events. To represent the CRISPR-induced knockout, bases chr11:119,339,595–119,347,825 were removed *in silico,* and the resulting deletion junction was retained with 20 kb of flanking sequences on each side. The modified sequence was written in FASTA format and concatenated with the unmodified chromosome 11 sequence to generate a combined wild-type and knockout-allele reference. The combined reference was indexed and FASTQ reads were aligned using minimap2^59^ (v2.31) and SAMTools^60^ (v1.24). Reads were classified as wild-type, excised, or indel-containing according to alignment against the combined reference genome.

### Off-target prediction and analysis

Potential off-target sites for each gRNA were assessed using Off-Spotter^61^ against GRCh38, specifying an NGG PAM, a maximum of four mismatches, and the three PAM-proximal nucleotides as fixed seed positions. Predicted sites were reviewed according to mismatch number and genomic annotation. As no off-targets were located within coding regions, five off-targets per sgRNA in pre-mRNA transcripts were prioritized for further evaluation. PCR primers flanking sgRNA binding sites for each of these off-targets were designed using Primer Blast (Table S4) and synthesized using MERCK oligo services. Target genomic regions were amplified in 25 µL reactions containing 12.5 µL GoTaq Master Mix (Promega, #M7822), 2 µL primer mix (10 µM), and 100 ng genomic DNA in nuclease-free water. PCR was performed with an initial denaturation at 95°C for 2 min, followed by 35 cycles of denaturation at 95°C for 30 s, primer-specific annealing at 58–63°C for 30 s and extension at 72°C for 1 min. A final extension was performed at 72°C for 1 min. Amplification products were subsequently analyzed by agarose gel electrophoresis, and purified bands were sent for Sanger sequencing. Indel analysis was performed using Snapgene and Inference of CRISPR Edits tool^62^.

### Retinal Pigment Epithelium (RPE) differentiation and pigment-based RPE sorting

Control, patient (UCLi023-A or LORCF1-Clone1) and edited (UCLi023-A_mNHEJ or LORCF1-Clone1_mNHEJ) iPSC were differentiated into RPE using a previously described protocol^63^. Cells were cultured in “RPE medium”, consisting of Dulbecco’s modified Eagle’s medium (high glucose) (Thermo Fisher, #41966029) supplemented with 50 μM β-mercaptoethanol, (Thermo Fisher #11528926) 1× MEM nonessential amino acids (Thermo Fisher, #11140035) and Penicillin-Streptomycin (Thermo Fisher, #15140122), and supplemented with 20% knockout serum replacement (KSR) (Thermo Fisher, #10828010). During differentiation, cultures were sequentially treated with 10 mM nicotinamide (Sigma, #N0636) from day 0 to day 6, 100 ng/mL activin A (Thermo Fisher, #AF-120-14E) from day 7 to day 13, and 3 μM CHIR99021 (Merck, #SML1046) from day 13 until RPE isolation. Media were refreshed every 2–3 days throughout differentiation. After differentiation reached day 42, cell cultures containing pigmented foci were dissociated using Accutase (Merck, #A6964) at 37°C for 60 min to generate a single-cell suspension. Cells were passed through a 70 μm cell strainer (Greiner Bio-one, #542070) and washed with PBS.

For live-cell sorting, dissociated cells were incubated for 30 min at 4°C with antibodies against CD90-VioBlue (Miltenyi, #130-114-866) and CD57-PE/Vio770 (Miltenyi, #130-114-812)^64^. Following staining, cells were washed, resuspended in MACSQuant Tyto Running buffer (Miltenyi, #130-107-207), and loaded into high-speed cartridges (Miltenyi, #130-121-551). A Miltenyi MACSQuant Tyto cell sorter, adapted with an Axial Light Loss (ALL) module to detect pigmentation (WO2024264020)^23^ was used to purify RPE cells from differentiation cultures. Cells were identified using light scatter (SSC, BSV), and RPE cells within that population were identified based on high light absorbance (pigmentation), negative CD90 expression, and positive CD57 expression^23,64^. Sorting gates were sequentially established using side scatter (SSC) versus backscatter (BSV), BSV versus pigmentation (ALL), CD90 intensity and CD57 intensity.

Following sorting, cells were recovered and plated onto Matrigel-coated culture vessels at approximately 1.25 × 10^5^ cells/cm² in RPE medium supplemented with 4% KSR and Y-27632 dihydrochloride (TOCRIS, #1254) for the first week. RPE medium was supplemented with 4% KSR only thereafter, until cells were collected for analysis after at least 8 weeks in culture.

### Collection and immunostaining of RPE cells

UCLi023-A iPSC-RPE cells were taken forward for further molecular and functional analysis. Cells cultured in optical-bottom plates or transwell membrane inserts were washed with PBS and fixed *in situ* with 4% paraformaldehyde (Severn Biotech, #40-7401-10) for 15 min at RT. Following fixation, samples in plates were permeabilized with 0.1% Triton X-100 (Sigma-Aldrich, #X100) for 5 min. Inserts were cryoprotected for 24 h in 20% sucrose (Sigma-Aldrich, #RDD023), embedded in OCT compound (Thermo Fisher, #KMA-0100-00A) and cryosectioned at 10 μm thickness. Cryosections were mounted onto glass slides and allowed to air dry prior to staining.

Fixed cells and cryosections were blocked in 5% bovine serum albumin (BSA) (Sigma-Aldrich, #810533) in PBS for 1 h at RT. Samples were incubated with primary antibodies (Table S5) diluted in blocking buffer overnight at 4°C, followed by incubation with fluorescent conjugated secondary antibodies diluted at 1:1000 for 2 h at RT. Nuclei were counterstained with DAPI (Merck, #D9542). Optical-bottom plates were imaged directly, while cryosections were coverslipped using antifade mounting medium (Thermo Fisher, #P36941). Fluorescence images were acquired using LEICA Stellaris 5 or Stellaris 8 microscopes. All images for each experiment were acquired in a single session with constant exposure parameters.

### Western blot

Cell lysates were prepared using Laemmli buffer + HALT Protease inhibitor cocktail (Thermo Fisher, #78430) and boiled at 94°C for 15 min. Samples were separated using 4%-20% Mini-PROTEAN TGX precast gels (Bio-Rad, #4561096) under denaturing conditions in Tris/Glycine/SDS running buffer. Proteins were transferred onto PVDF membranes (Bio-Rad, #1704156) using the Trans-Blot Turbo Transfer System (Bio-Rad, #1704150EDU) according to the manufacturer’s instructions. Membranes were blocked in PBS containing 0.05% Tween-20 (PBS-T) supplemented with 5% skimmed milk for 2 h at RT and subsequently incubated with primary antibodies (Table S5) diluted in blocking buffer overnight at 4°C. Membranes were washed with PBS-T three times and incubated with the corresponding secondary antibody (Table S5) for 60 min at RT. After washing, membranes were imaged using a ChemiDoc MP system (Bio-Rad). Protein band intensities were quantified in ImageJ.

### RNA extractions and RT-qPCR

Total RNA was extracted from cells using the RNeasy Mini Kit (Qiagen, #74106) according to the manufacturer’s instructions. RNA was eluted in 30 µL RNase-free water and quantified by spectrophotometry (NanoDrop). cDNA was synthesized from 1 µg total RNA using the QuantiTect Reverse Transcription Kit (Qiagen, #205311) following the manufacturer’s protocol, including the genomic DNA elimination step. Resulting cDNA was diluted to a final volume of 200 µL and stored at −20°C until use. For each sample, Quantitative PCR (qPCR) was performed in triplicate using PowerUp™ SYBR™ Green Master Mix (Thermo Fisher, #A25742) on a Quant Studio™ 6 Flex real-time PCR system. Reactions were assembled in 96-well plates in a final volume of 10 µL containing 0.5 µL cDNA template and 0.2 µM of each primer (Table S6). Amplification was performed using standard SYBR Green cycling conditions and relative gene expression was calculated using the comparative Ct (ΔΔCt) method.

### Bulk RNA sequencing and read quantification

Total RNA was assessed for quality and integrity using the Agilent TapeStation with RNA ScreenTape assay (Agilent, #5067) following the manufacturer’s protocol. RNA integrity was evaluated based on electrophoretic profiles and RNA Integrity Number equivalent (RINe) values, and only samples meeting the predefined quality criteria were sent to Novogene for poly(A) capture-based bulk RNA sequencing. Gene counts were generated from the provided BAM and GRCh38.p12 GTF annotation files using HTSeq-count (v2.1.2), running with the non-unique-read overlap option (--nonunique=all).

### RNA-seq pre-processing and analysis

The initial dataset comprised 20 samples (5 control (BJ), 4 UCLi023-A, 5 UCLi023-A edited, 4 LORCF1-Clone1 and 2 LORCF1-Clone1 edited) and 58,735 annotated genes, with metadata describing patient line, editing status, biological label and sequencing batch (Supplementary Figure S4C). One control sample (BJ1) was excluded because of reduced transcript abundance and gene detection, leaving 19 samples (Figure S4A). Counts and metadata were stored in the AnnData format (v0.12.0). Lowly expressed genes were excluded by requiring each gene to have at least 24 counts in a sufficient proportion of samples belonging to at least one experimental condition. This filtering retained 22,647 genes for downstream analysis. For exploratory analyses, counts were normalized to 10,000 counts per sample, log1p-transformed and scaled with values capped at 10 before principal component analysis in Scanpy (v1.12). Associations between principal components and sample covariates were assessed using decoupler (v2.1.6).

Differential expression was performed on unnormalized counts using PyDESeq2 (v0.5.4) with the design formula ∼ CultureBatch + Condition, where Condition combined patient line (UCLi023-A or LORCF1-Clone1) and editing status. Wald tests were used to compare patient versus control, edited versus patient and edited versus control samples for each patient line. P values were adjusted using the Benjamini-Hochberg method, and genes with p_adj_ < 0.05 were considered differentially expressed. Downstream manuscript analyses were restricted to UCLi023-A because editing status and batch were confounded for LORCF1-Clone1. The UCLi023-A subset comprised four control, four patient and five edited samples. For visualization only, DESeq2-normalized counts were log-transformed and batch-adjusted with ComBat in Scanpy. Genes with p_adj_ < 0.2 in the patient-versus-control or edited-versus-patient contrasts, together with *C1QTNF5* and *MFRP*, defined a 2441-gene feature set used for PCA, k-nearest-neighbour graph construction and UMAP visualization.

Genes were ranked by the signed Wald statistic from each of the PyDESeq2 contrasts previously described. MSigDB Hallmark gene sets were inferred using the decoupler univariate linear-model method and filtered at P_adj_ < 0.05. Pre-ranked gene-set enrichment analysis was performed with GSEApy (v1.1.12) using the GO Biological Process 2025 collection, retaining terms with FDR q-val < 0.1. For the treatment-response heatmap, terms with opposite normalized enrichment-score directions between the patient-versus-control and edited-versus-patient contrasts were selected when either contrast had q <= 0.1. Leading-edge genes were combined across contrasts; redundant or poorly interpretable terms were removed, and signatures were ordered by average-linkage hierarchical clustering using correlation distance. *C1QTNF5* and *MFRP* were included as an editing-target group. Heatmaps show batch-adjusted, scaled expression values grouped by biological label.

### Electron microscopy and basal thickness quantifications

Transwell inserts with iPSC-derived RPE cells were fixed in 2% paraformaldehyde, 2% glutaraldehyde in 0.1 M sodium cacodylate buffer at pH 7.4 for 1 h at RT. Cells were then incubated in 1% osmium tetroxide, 1.5% potassium ferrocyanide in distilled water for 1 h at RT before *en bloc* staining in undiluted UA-Zero (Agar Scientific, #MD16-194) for 30 min at RT. The cells were dehydrated using an increasing ethanol concentration series (50, 70, 90, 100%), followed by incubation in Epon for two 2 h cycles at RT before being embedded in fresh Epon and left for 24 hours at 60 °C. 100nm ultrathin sections were cut and images acquired on an Advanced Microscopy Technologies (AMT) NanoSprint 12 camera mounted on a JEOL 1400Plus transmission electron microscope.

Fields containing a clearly identifiable RPE-transwell interface at 12,000x and 15,000x direct magnification were used for lamina thickness quantification. Quantification was performed using the VasoMetrics^65^ macro (ImageJ/FIJI), modified to segment the basal region of the interface and measure its local thickness (Figure S6). Measurements were calibrated using the image scale. Crossline length input (in pixels) = 800. Distance between cross-lines input (μm) = 0.1.

### Lipid droplet analysis

Z-Stacks of iPSC-derived RPE co-stained with BODIPY, Phalloidin and DAPI (Table S5) were analyzed using Imaris (v10.0.1, Oxford Instruments). BODIPY-positive lipid droplets were segmented using the Particles tool and quantified by volume (μm^3^). All images within each experiment were batch-processed using identical parameters. Segmentation quality was assessed by visual inspection, and images with failed or inaccurate lipid droplet segmentation were excluded from analysis.

### Trans-Epithelial Electrical Resistance

Trans-epithelial electrical resistance (TEER) was measured using an EVOM Manual EVM-MT-03-01 resistance meter fitted with STX4 electrodes. Prior to measurement, medium was replaced with 250 µL in the apical compartment and 650 µL in the basolateral compartment. Before use, the electrodes were disinfected in 70% ethanol for 5–10 min, rinsed thoroughly with sterile water and equilibrated in sterile phosphate-buffered saline or culture medium for at least 5 min. The instrument was operated in resistance mode (Ω) and blanked using cell-culture medium. Electrodes were positioned vertically with both sensor tips immersed in the apical and basolateral media without contacting the cell layer. The electrode depth was kept constant between measurements. Readings were recorded after stabilization for at least 5 s. Cell-free inserts containing equivalent medium volumes were measured as controls. Area-normalized TEER was calculated as:

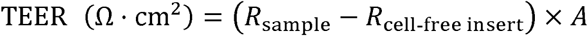

where *R* is the measured resistance and *A* is the membrane surface area. For 24-well inserts, an area of 0.3316 cm² was used.

### Dextran Permeability

iPSC-derived RPE cells were cultured on transwell inserts for 9 weeks. On the day of the assay, 4-kDa fluorescein isothiocyanate (FITC)-labelled dextran (1 mg/mL; Sigma-Aldrich, FD500S) was prepared in X-VIVO medium (Lonza, #BP04-743Q). Before dextran addition, a 25-µL medium sample was collected from the basal compartment for background fluorescence measurement. FITC–dextran solution (25 µL) was then added to the apical compartment containing 225 µL of X-VIVO medium. Basal medium samples were collected hourly for 5 h, and fluorescence was measured using a FLUOstar OPTIMA microplate reader (BMG LABTECH). Two technical replicates were analyzed for each experimental condition.

### Statistical Analysis

Statistical analyses were performed in GraphPad Prism v8.4.2. Data are presented as mean (SD) unless otherwise stated. Normality was assessed using Anderson-Darling or Kolmogorov-Smirnov tests. For comparisons between two groups, two-tailed unpaired Student’s t-tests were used. For comparisons involving multiple groups, one- or two-way ANOVA followed by Tukey’s multiple-comparison test was performed. Where assumptions of normality were not met, Kruskal-Wallis tests followed by Dunn’s multiple-comparison test were used. Adjusted P values <0.05 were considered statistically significant.

## Data Availability

All data generated or analyzed during this study are included in this published article and its Supplementary Information files. All custom scripts and code used for data processing, analysis, and figure generation are available on GitHub at https://github.com/MacularDisease/L-ORD_allele_excision

## Acknowledgements

This research was funded by Moorfields Eye Charity supported by two philanthropic donations and a donation from the Mason le Page Charitable Trust; the Macular Society; The Odette Maymon Fund, supported by The Amar-Frances & Foster-Jenkins Trust; UCL Translational Research Office; a Chancellor’s Fellowship Award from the University of Edinburgh; a Company of Biologists Travel Fellowship; a British Society for Gene and Cell Therapy Undergraduate Research Bursary and a Replacing Animal Research Summer Studentship. This research was supported by the NIHR Moorfields Biomedical Research Centre. The authors would like to thank the patients with L-ORD for their involvement and support of this research.

We dedicate this paper to our late colleague and friend, Professor Pete Coffey. His groundbreaking efforts to develop treatments for macular disease from the bench to clinic remain an enduring inspiration for our work.

## Author contributions

Conceptualization: A.A-C.F. and A-J.F.C.; Data curation: A.A-C.F., F.C.R and A-J.F.C.; Formal analysis: A.A-C.F. and F.C.R.; Funding acquisition: and A.A-C.F., C.T. and A-J.F.C.; Investigation: A.A-C.F., Z.B., T.B., C.M.S., C.T., A.S., M.M., S.K., K.S., M.R. and A-J.F.C.; Methodology: A.A-C.F., F.C.R., T.B., M.R. and A-J.F.C.; Project administration: A.A-C.F. and A-J.F.C.; Resources: A.A-C.F., C.M.S., B.D., R.S., M.M., S.K., K.S., K.B., M.R. and A-J.F.C.; Software: A.A-C.F. and F.C.R.; Supervision: A.A-C.F. and A-J.F.C.; Validation: A.A-C.F., F.C.R, M.R. and A-J.F.C.; Visualization: A.A-C.F., F.C.R., T.B. and A-J.F.C.; Writing – draft: A.A-C.F., F.C.R., M.M., S.K., K.S. and A-J.F.C.; Writing review and editing: A.A-C.F., F.C.R., T.B., C.M.S., S.K., K.S., M.R. and A-J.F.C.

## Supplemental information

### Supplemental Tables

**Table S1:** Allele-resolved SNVs across the MFRP-C1QTNF5 locus in L-ORD cohort. Allele-resolved variants detected by long-read ONT sequencing are shown across 14 individuals with L-ORD. Each row represents a variant, annotated by genomic position, dbSNP identifier where available, and alternate allele frequency if known (gnomAD repository used as reference). For each individual, variants are assigned to the wild-type (W) or mutant (M) allele. Filled boxes (⍰) denote variant presence and empty boxes (⍰) denote absence. Genomic positions are provided as chromosome-position-reference-alternate allele. Table S2. Differentially regulated gene ontology terms. GO terms found differentially regulated (FDR q-val <0.1) in Patient vs Control and Edited vs Patient contrasts. Table shows NES, FDR q-values and percentage of genes that were found significantly changed for each GO term and comparison. NES = Normalized Enrichment Score.

| **Genomic Position (GRCh38)** | **dbSNP ID** | **Alt. Allele Freq.** | **LON_C10** |  | **UNI_E1** |  | **UNI_K8** |  | **GER_T** |  | **GER_A** |  | **EDI_2** |  | **EDI_3** |  |
|  |  |  | **W** | **M** | **W** | **M** | **W** | **M** | **W** | **M** | **W** | **M** | **W** | **M** | **W** | **M** |
|---|---|---|---|---|---|---|---|---|---|---|---|---|---|---|---|---|
| 11-119339574-G-C | rs111033578 | 7.43E-06 | ☐ | ☒ | ☐ | ☒ | ☐ | ☒ | ☐ | ☒ | ☐ | ☒ | ☐ | ☒ | ☐ | ☒ |
| 11-119339873-G-T | rs1135258 | 0.432 | ☐ | ☐ | ☐ | ☐ | ☐ | ☐ | ☒ | ☐ | ☒ | ☐ | ☒ | ☐ | ☐ | ☐ |
| 11-119341653-C-T | rs138370910 | 6.9E-03 | ☐ | ☐ | ☐ | ☐ | ☐ | ☐ | ☐ | ☐ | ☐ | ☐ | ☐ | ☐ | ☐ | ☐ |
| 11-119342593-C-A | rs11217241 | 6.2E-07 | ☐ | ☐ | ☒ | ☐ | ☐ | ☐ | ☐ | ☐ | ☐ | ☐ | ☐ | ☐ | ☐ | ☐ |
| 11-119343072-A-T | rs948411 | 0.131 | ☐ | ☒ | ☐ | ☒ | ☒ | ☒ | ☐ | ☐ | ☐ | ☐ | ☐ | ☒ | ☐ | ☒ |
| 11-119343425-A-G | rs948412 | 0.143 | ☐ | ☒ | ☐ | ☒ | ☒ | ☒ | ☐ | ☐ | ☐ | ☐ | ☐ | ☒ | ☐ | ☒ |
| 11-119343582-G-A | rs1893176 | 0.494 | ☐ | ☒ | ☐ | ☐ | ☐ | ☐ | ☒ | ☐ | ☒ | ☐ | ☒ | ☒ | ☐ | ☒ |
| 11-119344000-C-T | rs45575342 | 4.4E-03 | ☐ | ☐ | ☐ | ☐ | ☐ | ☐ | ☐ | ☐ | ☐ | ☐ | ☐ | ☐ | ☐ | ☐ |
| 11-119344061-A-G | rs948413 | 0.568 | ☒ | ☐ | ☐ | ☐ | ☒ | ☐ | ☒ | ☐ | ☒ | ☐ | ☒ | ☐ | ☐ | ☐ |
| 11-119344088-T-C | rs948414 | 0.615 | ☒ | ☒ | ☐ | ☒ | ☒ | ☒ | ☒ | ☐ | ☐ | ☐ | ☒ | ☒ | ☒ | ☒ |
| 11-119344455-C-T | rs10790289 | 0.513 | ☒ | ☐ | ☒ | ☐ | ☒ | ☐ | ☒ | ☐ | ☒ | ☐ | ☐ | ☐ | ☐ | ☐ |
| 11-119344543-G-C | rs2509388 | 0.556 | ☒ | ☐ | ☒ | ☐ | ☒ | ☐ | ☒ | ☐ | ☒ | ☐ | ☐ | ☐ | ☐ | ☐ |
| 11-119344546-C-T | rs10892350 | 0.535 | ☒ | ☐ | ☒ | ☐ | ☒ | ☐ | ☒ | ☐ | ☒ | ☐ | ☐ | ☐ | ☐ | ☐ |
| 11-119345191-C-T | rs12421909 | 0.083 | ☐ | ☐ | ☐ | ☐ | ☐ | ☐ | ☐ | ☒ | ☒ | ☒ | ☐ | ☐ | ☐ | ☐ |
| 11-119345281-G-A | rs73004833 | 0.067 | ☐ | ☐ | ☐ | ☐ | ☐ | ☐ | ☐ | ☐ | ☐ | ☐ | ☐ | ☐ | ☐ | ☐ |
| 11-119345521-A-G | rs2510143 | 0.947 | ☒ | ☒ | ☒ | ☒ | ☒ | ☒ | ☒ | ☒ | ☒ | ☒ | ☒ | ☒ | ☒ | ☒ |
| 11-119345569-G-A | rs36015759 | 0.213 | ☒ | ☐ | ☐ | ☐ | ☐ | ☐ | ☐ | ☐ | ☐ | ☐ | ☐ | ☐ | ☐ | ☐ |
| 11-119345794-C-T | rs3814762 | 0.305 | ☐ | ☒ | ☐ | ☒ | ☒ | ☒ | ☐ | ☐ | ☐ | ☐ | ☐ | ☒ | ☒ | ☒ |
| 11-119346544-C-T | rs883247 | 0.587 | ☐ | ☒ | ☐ | ☒ | ☒ | ☒ | ☐ | ☒ | ☒ | ☒ | ☒ | ☒ | ☒ | ☒ |
| 11-119346601-G-A | rs883245 | 0.528 | ☐ | ☒ | ☐ | ☒ | ☒ | ☒ | ☐ | ☒ | ☒ | ☒ | ☒ | ☒ | ☒ | ☒ |
| 11-119346745-C-T | rs948415 | 0.594 | ☐ | ☒ | ☐ | ☐ | ☒ | ☒ | ☐ | ☒ | ☒ | ☒ | ☒ | ☒ | ☒ | ☒ |
| 11-119346846-G-A | rs3814760 | 0.579 | ☐ | ☒ | ☐ | ☒ | ☒ | ☒ | ☐ | ☒ | ☒ | ☒ | ☒ | ☒ | ☒ | ☐ |
| 11-119346870-C-T | rs3814759 | 0.581 | ☐ | ☒ | ☐ | ☐ | ☒ | ☒ | ☐ | ☒ | ☒ | ☒ | ☒ | ☒ | ☒ | ☒ |
| 11-119346896-A-AT | rs3841470 | 0.648 | ☐ | ☒ | ☐ | ☒ | ☒ | ☒ | ☒ | ☒ | ☒ | ☒ | ☒ | ☒ | ☒ | ☒ |
| 11-119347108-A-G | rs3814758 | 0.588 | ☐ | ☒ | ☐ | ☒ | ☒ | ☒ | ☒ | ☒ | ☒ | ☒ | ☒ | ☒ | ☒ | ☒ |
| 11-119347225-G-T | rs3814757 | 0.578 | ☐ | ☐ | ☐ | ☒ | ☒ | ☒ | ☐ | ☒ | ☒ | ☒ | ☒ | ☒ | ☒ | ☒ |
| 11-119347229-G-C | rs3814756 | 0.578 | ☐ | ☒ | ☐ | ☒ | ☐ | ☐ | ☒ | ☒ | ☒ | ☒ | ☒ | ☒ | ☒ | ☒ |
| 11-119347235-G-A | rs3814755 | 0.579 | ☐ | ☒ | ☐ | ☒ | ☐ | ☐ | ☒ | ☒ | ☒ | ☒ | ☒ | ☒ | ☒ | ☒ |
| 11-119347247-C-T | rs3814754 | 0.579 | ☐ | ☒ | ☐ | ☒ | ☒ | ☒ | ☒ | ☒ | ☒ | ☒ | ☒ | ☒ | ☒ | ☒ |
| 11-119347820-T-G | rs10892351 | 0.576 | ☐ | ☒ | ☐ | ☒ | ☒ | ☒ | ☒ | ☒ | ☒ | ☒ | ☒ | ☒ | ☒ | ☒ |
| 11-119347832-T-C | rs10790290 | 0.580 | ☐ | ☒ | ☐ | ☒ | ☒ | ☒ | ☒ | ☒ | ☒ | ☒ | ☒ | ☒ | ☒ | ☒ |
| 11-119347843-T-C | rs10892352 | 0.581 | ☐ | ☒ | ☐ | ☒ | ☒ | ☒ | ☒ | ☒ | ☒ | ☒ | ☒ | ☒ | ☒ | ☒ |
| **Genomic Position (GRCh38)** | **dbSNP ID** | **Allele Freq.** | **LON_C10** |  | **UNI_E1** |  | **UNI_K8** |  | **GER_T** |  | **GER_A** |  | **EDI_2** |  | **EDI_3** |  |
|  |  |  | **W** | **M** | **W** | **M** | **W** | **M** | **W** | **M** | **W** | **M** | **W** | **M** | **W** | **M** |
| 11-119347906-A-T | rs7927959 | 0.580 | ☐ | ☒ | ☐ | ☒ | ☒ | ☒ | ☒ | ☒ | ☒ | ☒ | ☒ | ☒ | ☒ | ☒ |
| 11-119347938-G-A | rs12577147 | 0.308 | ☐ | ☐ | ☐ | ☐ | ☒ | ☐ | ☐ | ☐ | ☐ | ☐ | ☒ | ☐ | ☒ | ☐ |
| 11-119348002-G-C | rs7928348 | 0.587 | ☐ | ☒ | ☐ | ☒ | ☒ | ☒ | ☒ | ☒ | ☒ | ☒ | ☒ | ☒ | ☒ | ☒ |
| 11-119348069-C-T | rs45604732 | 0.006 | ☐ | ☐ | ☐ | ☐ | ☐ | ☐ | ☐ | ☐ | ☐ | ☐ | ☐ | ☐ | ☐ | ☐ |
| 11-119348220-C-T | rs1893265 | 0.583 | ☐ | ☒ | ☐ | ☒ | ☒ | ☒ | ☒ | ☒ | ☒ | ☒ | ☒ | ☒ | ☒ | ☒ |
| 11-119348390-C-T | rs576672348 | 7.8E-4 | ☐ | ☐ | ☐ | ☒ | ☐ | ☒ | ☐ | ☐ | ☐ | ☐ | ☐ | ☒ | ☐ | ☒ |
| 11-119348414-G-T | rs1320679 | 0.586 | ☐ | ☒ | ☐ | ☒ | ☒ | ☒ | ☒ | ☒ | ☒ | ☒ | ☒ | ☒ | ☒ | ☒ |
| 11-119348510-A-T | rs1401936611 | 0.0001 | ☐ | ☐ | ☐ | ☐ | ☐ | ☐ | ☐ | ☐ | ☐ | ☐ | ☐ | ☐ | ☐ | ☐ |
| 11-119348601-G-A | rs11217245 | 0.587 | ☐ | ☒ | ☐ | ☒ | ☒ | ☒ | ☒ | ☐ | ☒ | ☒ | ☒ | ☒ | ☒ | ☒ |
| 11-119348650-C-A | rs11217246 | 0.581 | ☐ | ☒ | ☐ | ☒ | ☒ | ☒ | ☒ | ☒ | ☒ | ☒ | ☒ | ☒ | ☒ | ☒ |
| 11-119348797-G-A | rs1940803 | 0.583 | ☐ | ☒ | ☐ | ☒ | ☒ | ☒ | ☒ | ☒ | ☒ | ☒ | ☒ | ☒ | ☒ | ☒ |
| 11-119348857-T-G | rs11217247 | 0.0002 | ☐ | ☐ | ☐ | ☒ | ☐ | ☐ | ☒ | ☒ | ☒ | ☒ | ☒ | ☒ | ☒ | ☒ |
| 11-119348862-TTTT>AAAA | rs1565298015 |  | ☐ | ☒ | ☐ | ☒ | ☒ | ☒ | ☒ | ☒ | ☒ | ☒ | ☒ | ☒ | ☒ | ☒ |
| 11-119348868-T-A | rs537195279 | 0.007 | ☐ | ☐ | ☐ | ☐ | ☐ | ☐ | ☐ | ☐ | ☐ | ☐ | ☒ | ☐ | ☐ | ☐ |
| 11-119348991-T-TA | rs34121186 | 0.588 | ☐ | ☒ | ☐ | ☒ | ☒ | ☒ | ☒ | ☒ | ☒ | ☒ | ☒ | ☒ | ☒ | ☒ |
| 11-119349082-G-C | rs575844326 | 0.007 | ☐ | ☐ | ☐ | ☐ | ☐ | ☐ | ☐ | ☐ | ☐ | ☐ | ☐ | ☐ | ☐ | ☐ |
| 11-119349109-A-C | rs7932145 | 0.591 | ☐ | ☒ | ☐ | ☒ | ☒ | ☒ | ☒ | ☒ | ☒ | ☒ | ☒ | ☒ | ☒ | ☒ |
| 11-119349203-G-A | rs7932565 | 0.587 | ☐ | ☒ | ☐ | ☒ | ☒ | ☒ | ☒ | ☒ | ☒ | ☒ | ☒ | ☒ | ☒ | ☒ |
| 11-119349218-G-A | rs542777147 | 0.0067 | ☐ | ☐ | ☐ | ☐ | ☐ | ☐ | ☐ | ☐ | ☐ | ☐ | ☐ | ☐ | ☐ | ☐ |
| 11-119349302-G-C | rs7932692 | 0.589 | ☐ | ☒ | ☐ | ☒ | ☒ | ☒ | ☒ | ☒ | ☒ | ☒ | ☒ | ☒ | ☒ | ☒ |
| 11-119349491-C-T | rs554481797 | 0.006 | ☐ | ☐ | ☐ | ☐ | ☐ | ☐ | ☐ | ☐ | ☐ | ☐ | ☐ | ☐ | ☐ | ☐ |
| 11-119349685-T-C | rs113863182 | 0.649 | ☐ | ☒ | ☐ | ☒ | ☒ | ☒ | ☒ | ☒ | ☒ | ☒ | ☒ | ☒ | ☒ | ☒ |
| 11-119349773-G-C | rs7480948 | 0.585 | ☒ | ☒ | ☐ | ☒ | ☒ | ☒ | ☒ | ☒ | ☒ | ☒ | ☒ | ☒ | ☒ | ☒ |
| 11-119349791-C-T | rs183416464 | 0.01204 | ☐ | ☐ | ☐ | ☐ | ☐ | ☐ | ☐ | ☐ | ☐ | ☒ | ☐ | ☐ | ☐ | ☐ |
| 11-119349841-G-A | rs11217249 | 0.587 | ☐ | ☒ | ☐ | ☒ | ☒ | ☒ | ☒ | ☒ | ☒ | ☒ | ☒ | ☒ | ☒ | ☒ |
| 11-119349978-C-T | rs371564415 | 0.007 | ☐ | ☐ | ☐ | ☐ | ☐ | ☐ | ☐ | ☐ | ☐ | ☐ | ☐ | ☐ | ☐ | ☐ |
| 11-119350129-G-A | rs12421814 | 0.588 | ☐ | ☒ | ☐ | ☒ | ☒ | ☒ | ☒ | ☒ | ☒ | ☒ | ☒ | ☒ | ☒ | ☒ |
| 11-119350236-T-C | rs12417736 | 0.61 | ☐ | ☒ | ☐ | ☒ | ☒ | ☒ | ☒ | ☒ | ☒ | ☒ | ☒ | ☒ | ☒ | ☒ |
| 11-119350368-A-G | rs7358397 | 0.612 | ☐ | ☒ | ☐ | ☒ | ☒ | ☒ | ☒ | ☒ | ☒ | ☒ | ☒ | ☒ | ☒ | ☒ |
| 11- 119350680-G-GA |  |  | ☐ | ☐ | ☐ | ☐ | ☐ | ☐ | ☐ | ☐ | ☐ | ☐ | ☐ | ☐ | ☐ | ☐ |
| 11-119350684-A-T |  |  | ☒ | ☒ | ☐ | ☐ | ☐ | ☐ | ☐ | ☐ | ☐ | ☐ | ☐ | ☐ | ☐ | ☐ |
| **Genomic Position (GRCh38)** | **dbSNP ID** | **Allele Freq.** | **EDI_4** |  | **EDI_5** |  | **EDI_11** |  | **EDI_12** |  | **EDI_15** |  | **EDI_17** |  | **EDI_18** |  |
|  |  |  | **W** | **M** | **W** | **M** | **W** | **M** | **W** | **M** | **W** | **M** | **W** | **M** | **W** | **M** |
| 11-119339574-G-C | rs111033578 | 7.43E-06 | ☒ | ☒ | ☐ | ☒ | ☐ | ☒ | ☐ | ☒ | ☐ | ☒ | ☐ | ☒ | ☐ | ☒ |
| 11-119339873-G-T | rs1135258 | 0.432 | ☐ | ☐ | ☐ | ☐ | ☒ | ☐ | ☐ | ☐ | ☒ | ☐ | ☒ | ☐ | ☒ | ☐ |
| 11-119341653-C-T | rs138370910 | 6.9E-03 | ☐ | ☐ | ☐ | ☐ | ☒ | ☐ | ☐ | ☐ | ☐ | ☐ | ☐ | ☐ | ☒ | ☐ |
| 11-119342593-C-A | rs11217241 | 6.2E-07 | ☐ | ☐ | ☐ | ☐ | ☐ | ☐ | ☐ | ☐ | ☐ | ☐ | ☐ | ☐ | ☐ | ☐ |
| 11-119343072-A-T | rs948411 | 0.131 | ☐ | ☒ | ☐ | ☒ | ☐ | ☒ | ☐ | ☒ | ☐ | ☒ | ☐ | ☒ | ☐ | ☒ |
| 11-119343425-A-G | rs948412 | 0.143 | ☐ | ☒ | ☐ | ☒ | ☐ | ☒ | ☐ | ☒ | ☐ | ☒ | ☐ | ☒ | ☐ | ☒ |
| 11-119343582-G-A | rs1893176 | 0.494 | ☐ | ☒ | ☒ | ☒ | ☒ | ☒ | ☐ | ☒ | ☒ | ☒ | ☒ | ☒ | ☒ | ☒ |
| 11-119344000-C-T | rs45575342 | 4.4E-03 | ☐ | ☐ | ☒ | ☐ | ☐ | ☐ | ☐ | ☐ | ☐ | ☐ | ☐ | ☐ | ☐ | ☐ |
| 11-119344061-A-G | rs948413 | 0.568 | ☐ | ☐ | ☐ | ☐ | ☒ | ☐ | ☒ | ☐ | ☒ | ☐ | ☒ | ☐ | ☒ | ☐ |
| 11-119344088-T-C | rs948414 | 0.615 | ☐ | ☒ | ☐ | ☒ | ☐ | ☒ | ☐ | ☒ | ☒ | ☒ | ☒ | ☒ | ☐ | ☒ |
| 11-119344455-C-T | rs10790289 | 0.513 | ☐ | ☐ | ☐ | ☐ | ☒ | ☐ | ☐ | ☐ | ☒ | ☐ | ☒ | ☐ | ☒ | ☐ |
| 11-119344543-G-C | rs2509388 | 0.556 | ☐ | ☐ | ☐ | ☐ | ☒ | ☐ | ☐ | ☐ | ☒ | ☐ | ☒ | ☐ | ☒ | ☐ |
| 11-119344546-C-T | rs10892350 | 0.535 | ☐ | ☐ | ☐ | ☐ | ☒ | ☐ | ☐ | ☐ | ☒ | ☐ | ☒ | ☐ | ☒ | ☐ |
| 11-119345191-C-T | rs12421909 | 0.083 | ☒ | ☐ | ☐ | ☐ | ☐ | ☐ | ☐ | ☐ | ☐ | ☐ | ☐ | ☐ | ☐ | ☐ |
| 11-119345281-G-A | rs73004833 | 0.067 | ☐ | ☐ | ☐ | ☐ | ☐ | ☐ | ☒ | ☐ | ☐ | ☐ | ☐ | ☐ | ☐ | ☐ |
| 11-119345521-A-G | rs2510143 | 0.947 | ☒ | ☒ | ☒ | ☒ | ☒ | ☒ | ☒ | ☒ | ☒ | ☒ | ☒ | ☒ | ☒ | ☒ |
| 11-119345569-G-A | rs36015759 | 0.213 | ☐ | ☐ | ☐ | ☐ | ☐ | ☐ | ☐ | ☐ | ☐ | ☐ | ☐ | ☐ | ☐ | ☐ |
| 11-119345794-C-T | rs3814762 | 0.305 | ☐ | ☒ | ☐ | ☒ | ☐ | ☒ | ☐ | ☒ | ☐ | ☒ | ☐ | ☒ | ☐ | ☒ |
| 11-119346544-C-T | rs883247 | 0.587 | ☒ | ☒ | ☒ | ☒ | ☐ | ☒ | ☒ | ☒ | ☐ | ☒ | ☐ | ☒ | ☐ | ☒ |
| 11-119346601-G-A | rs883245 | 0.528 | ☒ | ☒ | ☒ | ☒ | ☐ | ☒ | ☒ | ☒ | ☐ | ☒ | ☐ | ☒ | ☐ | ☒ |
| 11-119346745-C-T | rs948415 | 0.594 | ☒ | ☒ | ☒ | ☒ | ☐ | ☒ | ☒ | ☒ | ☐ | ☒ | ☐ | ☒ | ☐ | ☒ |
| 11-119346846-G-A | rs3814760 | 0.579 | ☒ | ☒ | ☒ | ☒ | ☐ | ☒ | ☒ | ☒ | ☐ | ☒ | ☐ | ☒ | ☐ | ☒ |
| 11-119346870-C-T | rs3814759 | 0.581 | ☒ | ☒ | ☒ | ☒ | ☐ | ☒ | ☒ | ☒ | ☐ | ☒ | ☐ | ☒ | ☐ | ☒ |
| 11-119346896-A-AT | rs3841470 | 0.648 | ☒ | ☒ | ☒ | ☒ | ☐ | ☒ | ☒ | ☒ | ☐ | ☒ | ☐ | ☐ | ☐ | ☒ |
| 11-119347108-A-G | rs3814758 | 0.588 | ☒ | ☒ | ☒ | ☒ | ☐ | ☒ | ☒ | ☒ | ☐ | ☒ | ☐ | ☒ | ☐ | ☒ |
| 11-119347225-G-T | rs3814757 | 0.578 | ☒ | ☒ | ☒ | ☒ | ☐ | ☒ | ☒ | ☒ | ☐ | ☐ | ☐ | ☐ | ☐ | ☒ |
| 11-119347229-G-C | rs3814756 | 0.578 | ☒ | ☒ | ☒ | ☒ | ☐ | ☒ | ☒ | ☒ | ☐ | ☒ | ☐ | ☒ | ☐ | ☒ |
| 11-119347235-G-A | rs3814755 | 0.579 | ☒ | ☒ | ☒ | ☒ | ☐ | ☒ | ☒ | ☒ | ☐ | ☒ | ☐ | ☒ | ☐ | ☒ |
| 11-119347247-C-T | rs3814754 | 0.579 | ☒ | ☒ | ☒ | ☒ | ☐ | ☒ | ☒ | ☒ | ☐ | ☒ | ☐ | ☒ | ☐ | ☒ |
| 11-119347820-T-G | rs10892351 | 0.576 | ☐ | ☒ | ☒ | ☒ | ☐ | ☒ | ☒ | ☒ | ☐ | ☒ | ☐ | ☒ | ☐ | ☒ |
| 11-119347832-T-C | rs10790290 | 0.580 | ☒ | ☒ | ☒ | ☒ | ☐ | ☒ | ☒ | ☒ | ☐ | ☒ | ☐ | ☒ | ☐ | ☒ |
| 11-119347843-T-C | rs10892352 | 0.581 | ☒ | ☒ | ☒ | ☒ | ☐ | ☒ | ☒ | ☒ | ☐ | ☒ | ☐ | ☒ | ☐ | ☒ |
| 11-119347906-A-T | rs7927959 | 0.580 | ☒ | ☒ | ☒ | ☒ | ☐ | ☒ | ☒ | ☒ | ☐ | ☒ | ☐ | ☒ | ☐ | ☒ |
| **Genomic Position (GRCh38)** | **dbSNP ID** | **Allele Freq.** | **EDI_4** |  | **EDI_5** |  | **EDI_11** |  | **EDI_12** |  | **EDI_15** |  | **EDI_17** |  | **EDI_18** |  |
|  |  |  | **W** | **M** | **W** | **M** | **W** | **M** | **W** | **M** | **W** | **M** | **W** | **M** | **W** | **M** |
| 11-119347938-G-A | rs12577147 | 0.308 | ☐ | ☐ | ☐ | ☐ | ☐ | ☐ | ☐ | ☐ | ☐ | ☐ | ☐ | ☐ | ☐ | ☐ |
| 11-119348002-G-C | rs7928348 | 0.587 | ☒ | ☒ | ☒ | ☒ | ☐ | ☒ | ☒ | ☒ | ☐ | ☒ | ☐ | ☒ | ☐ | ☒ |
| 11-119348069-C-T | rs45604732 | 0.006 | ☒ | ☐ | ☒ | ☐ | ☐ | ☐ | ☐ | ☐ | ☐ | ☐ | ☐ | ☐ | ☐ | ☐ |
| 11-119348220-C-T | rs1893265 | 0.583 | ☒ | ☒ | ☒ | ☒ | ☐ | ☒ | ☒ | ☒ | ☐ | ☒ | ☐ | ☒ | ☐ | ☒ |
| 11-119348390-C-T | rs576672348 | 7.8E-4 | ☐ | ☒ | ☐ | ☐ | ☐ | ☒ | ☐ | ☒ | ☐ | ☒ | ☐ | ☒ | ☐ | ☒ |
| 11-119348414-G-T | rs1320679 | 0.586 | ☒ | ☒ | ☒ | ☒ | ☐ | ☒ | ☒ | ☒ | ☐ | ☒ | ☐ | ☒ | ☐ | ☒ |
| 11-119348510-A-T | rs1401936611 | 0.0001 | ☐ | ☐ | ☐ | ☐ | ☐ | ☐ | ☐ | ☐ | ☐ | ☐ | ☐ | ☐ | ☒ | ☐ |
| 11-119348601-G-A | rs11217245 | 0.587 | ☒ | ☒ | ☒ | ☒ | ☐ | ☒ | ☒ | ☒ | ☐ | ☒ | ☐ | ☒ | ☐ | ☒ |
| 11-119348650-C-A | rs11217246 | 0.581 | ☒ | ☒ | ☒ | ☒ | ☐ | ☒ | ☒ | ☒ | ☐ | ☒ | ☐ | ☒ | ☐ | ☒ |
| 11-119348797-G-A | rs1940803 | 0.583 | ☐ | ☒ | ☐ | ☒ | ☐ | ☒ | ☒ | ☒ | ☐ | ☒ | ☐ | ☒ | ☐ | ☒ |
| 11-119348857-T-G | rs11217247 | 0.0002 | ☒ | ☒ | ☒ | ☒ | ☐ | ☐ | ☒ | ☒ | ☐ | ☐ | ☐ | ☐ | ☐ | ☐ |
| 11-119348862-TTTT>AAAA | rs1565298015 |  | ☒ | ☒ | ☒ | ☒ | ☐ | ☒ | ☒ | ☒ | ☐ | ☒ | ☐ | ☒ | ☐ | ☐ |
| 11-119348868-T-A | rs537195279 | 0.007 | ☒ | ☐ | ☒ | ☐ | ☐ | ☐ | ☐ | ☐ | ☐ | ☐ | ☐ | ☐ | ☐ | ☐ |
| 11-119348991-T-TA | rs34121186 | 0.588 | ☒ | ☒ | ☒ | ☒ | ☐ | ☒ | ☒ | ☒ | ☐ | ☒ | ☐ | ☒ | ☐ | ☒ |
| 11-119349082-G-C | rs575844326 | 0.007 | ☒ | ☐ | ☒ | ☐ | ☐ | ☐ | ☐ | ☐ | ☐ | ☐ | ☐ | ☐ | ☐ | ☐ |
| 11-119349109-A-C | rs7932145 | 0.591 | ☒ | ☒ | ☒ | ☒ | ☐ | ☒ | ☒ | ☒ | ☐ | ☒ | ☐ | ☒ | ☐ | ☒ |
| 11-119349203-G-A | rs7932565 | 0.587 | ☒ | ☒ | ☒ | ☒ | ☐ | ☒ | ☒ | ☒ | ☐ | ☒ | ☐ | ☒ | ☐ | ☒ |
| 11-119349218-G-A | rs542777147 | 0.0067 | ☒ | ☐ | ☒ | ☐ | ☐ | ☐ | ☐ | ☐ | ☐ | ☐ | ☐ | ☐ | ☐ | ☐ |
| 11-119349302-G-C | rs7932692 | 0.589 | ☒ | ☒ | ☒ | ☒ | ☐ | ☒ | ☒ | ☒ | ☐ | ☒ | ☐ | ☒ | ☐ | ☒ |
| 11-119349491-C-T | rs554481797 | 0.006 | ☐ | ☐ | ☒ | ☒ | ☐ | ☐ | ☐ | ☐ | ☐ | ☐ | ☐ | ☐ | ☐ | ☐ |
| 11-119349685-T-C | rs113863182 | 0.649 | ☒ | ☒ | ☒ | ☒ | ☐ | ☒ | ☒ | ☒ | ☐ | ☒ | ☐ | ☒ | ☐ | ☒ |
| 11-119349773-G-C | rs7480948 | 0.585 | ☒ | ☒ | ☒ | ☒ | ☐ | ☒ | ☒ | ☒ | ☐ | ☒ | ☐ | ☒ | ☐ | ☒ |
| 11-119349791-C-T | rs183416464 | 0.01204 | ☐ | ☐ | ☐ | ☐ | ☐ | ☐ | ☐ | ☐ | ☐ | ☐ | ☐ | ☐ | ☐ | ☐ |
| 11-119349841-G-A | rs11217249 | 0.587 | ☒ | ☒ | ☒ | ☒ | ☐ | ☒ | ☒ | ☒ | ☐ | ☒ | ☐ | ☒ | ☐ | ☒ |
| 11-119349978-C-T | rs371564415 | 0.007 | ☒ | ☐ | ☒ | ☐ | ☐ | ☐ | ☐ | ☐ | ☐ | ☐ | ☐ | ☐ | ☐ | ☐ |
| 11-119350129-G-A | rs12421814 | 0.588 | ☒ | ☒ | ☒ | ☒ | ☐ | ☒ | ☒ | ☒ | ☐ | ☒ | ☐ | ☒ | ☐ | ☒ |
| 11-119350236-T-C | rs12417736 | 0.61 | ☒ | ☒ | ☒ | ☒ | ☐ | ☒ | ☒ | ☒ | ☐ | ☒ | ☐ | ☒ | ☐ | ☒ |
| 11-119350368-A-G | rs7358397 | 0.612 | ☒ | ☒ | ☒ | ☒ | ☐ | ☒ | ☒ | ☒ | ☐ | ☒ | ☐ | ☒ | ☐ | ☒ |
| 11- 119350680-G-GA |  |  | ☒ | ☒ | ☐ | ☐ | ☐ | ☐ | ☒ | ☒ | ☐ | ☐ | ☐ | ☐ | ☐ | ☐ |
| 11-119350684-A-T |  |  | ☐ | ☐ | ☐ | ☐ | ☐ | ☐ | ☐ | ☐ | ☐ | ☐ | ☐ | ☐ | ☐ | ☐ |

**Table S2:** Differentially regulated gene ontology terms. GO terms found differentially regulated (FDR q-val <0.1) in Patient vs Control and Edited vs Patient contrasts. Table shows NES, FDR q-values and percentage of genes that were found significantly changed for each GO term and comparison. NES = Normalized Enrichment Score.

| **GO TERM** | **NES (patient VS control)** | **FDR q-val (patient VS control)** | **Gene % (patient VS control)** | **NES (edited VS patient)** | **FDR q-val (edited VS patient)** | **Gene % (edited VS patient)** |
|---|---|---|---|---|---|---|
| Striated Muscle Contraction (GO:0006941) | -2.5184 | 0 | 6 08% | 1.942 | 0.09 | 10 76% |
| Heart Contraction (GO: 00600047) | -2.2711 | 0 | 4 34% | 1.8418 | 0.0734 | 8 31% |
| Sensory Organ Development (GO: 0007423) | -2.0613 | 0.0093 | 19 13% | 1.8472 | 0.0746 | 10 10% |
| Cardiac Muscle Contraction (GO: 0060048) | -2.0057 | 0.0215 | 6 87% | 1.7303 | 0.0925 | 8 31% |
| Endodermal Cell Differentiation (GO: 0035987) | 1.9631 | 0.0776 | 11 29% | -1.7757 | 0.0818 | 21 21% |
| Modulation of Chemical Synaptic Transmission (GO: 0050804) | -1.906 | 0.0651 | 17 68% | 1.7777 | 0.0817 | 9 05% |
| Muscle Contraction (GO:0006936) | -1.8536 | 0.0906 | 9 22% | 1.7338 | 0.0937 | 25 64% |
| Positive Regulation of Striated Muscle Cell Differentiation (GO:0051155) | -1.8414 | 0.0875 | 8 58% | 1.7843 | 0.0815 | 10 78% |

**Table S3:**
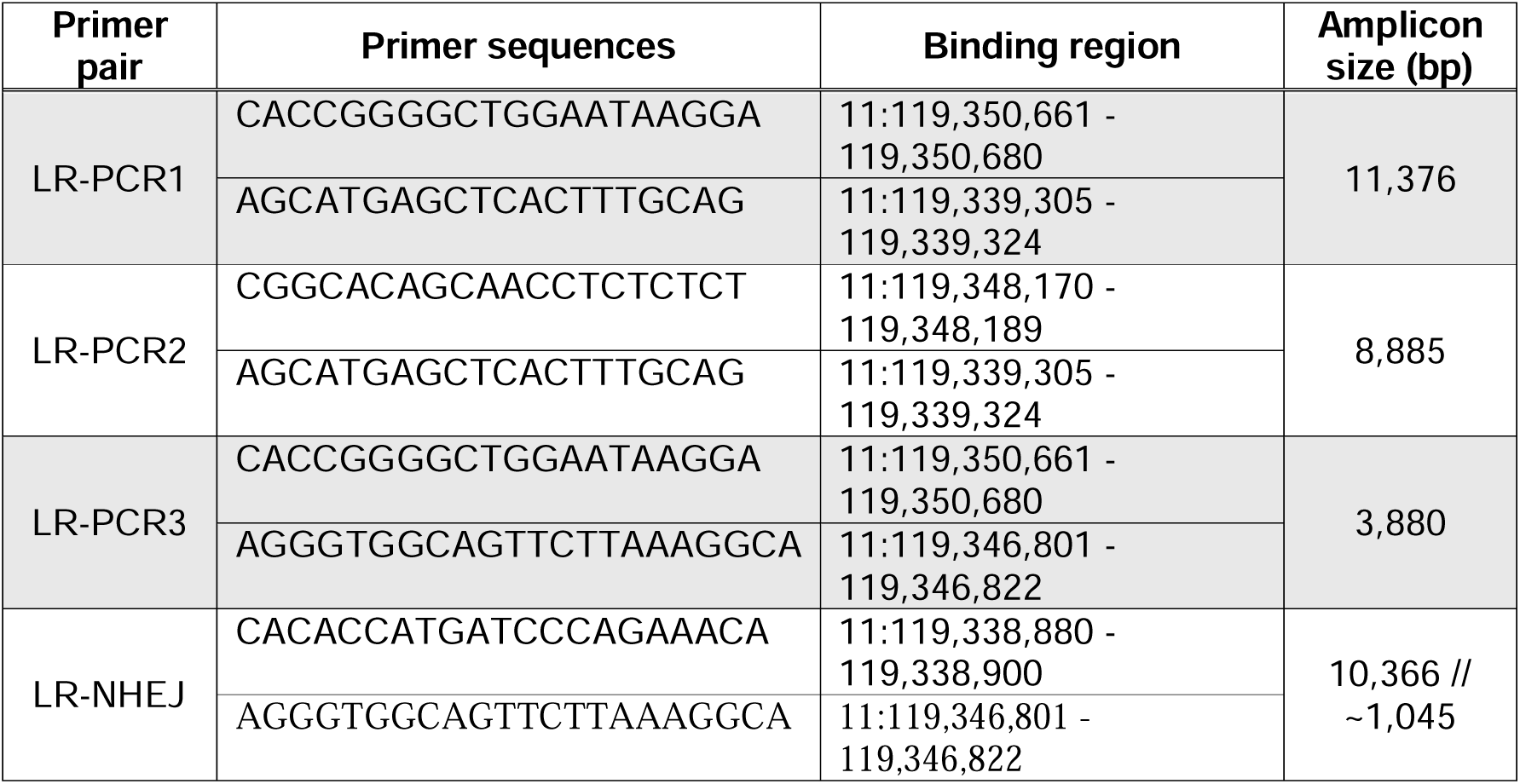
Primer pairs used for long-range PCR amplification and Nanopore sequencing. LR-NHEJ corresponds to primer pair used to assess multiplex NHEJ and produces two amplicons of different sizes. Primer sequences are shown in the 5′→3′ orientation. Genomic binding coordinates correspond to the GRCh38/hg38 reference genome. Amplicon sizes were calculated from primer binding positions.

**Table S4:**
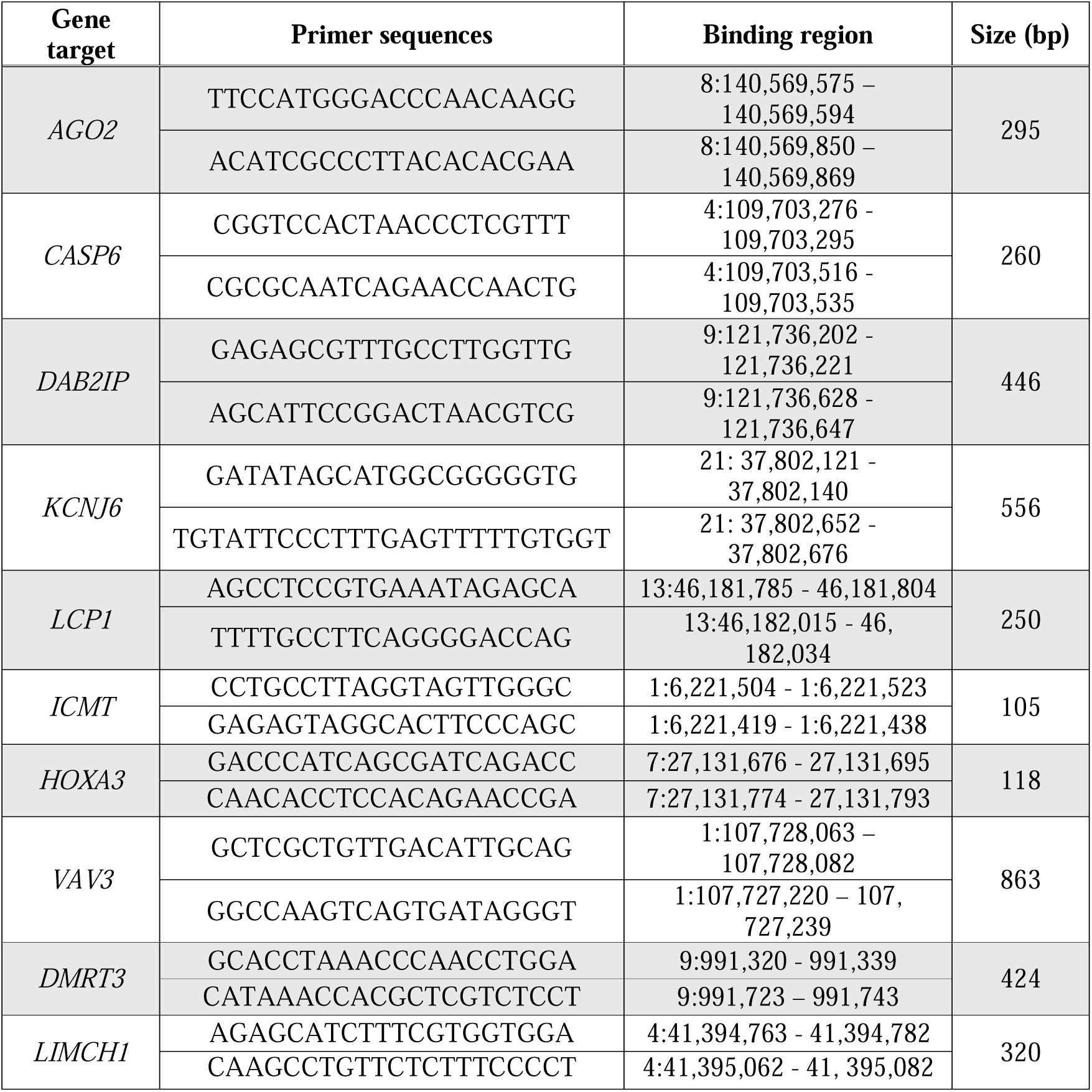
Primer pairs used for off-targets PCR amplification and Sanger sequencing. Primer sequences are shown in the 5′→3′ orientation. Genomic binding coordinates correspond to the GRCh38/hg38 reference genome. Amplicon sizes were calculated from primer binding positions.

**Table S5:** Primary and secondary antibodies and fluorescent staining reagents used for immunofluorescence and protein analyses. Reagents are listed with host species, dilution, supplier and catalogue number.

| **Antibody** | **Host Species** | **Dilution** | **Application** | **Supplier and Cat. No.** |
|---|---|---|---|---|
| ITGAV (Integrin aV) | Rabbit | 1:1000 | IF | Abcam, #ab92797 |
| MerTK | Rabbit | 1:1000 | IF | Abcam, #ab52968 |
| ATP1A (Na<sup>+</sup>/K<sup>+</sup> ATPase) | Mouse | 1:500 | IF | Abcam, #ab2873 |
| C1QTNF5 | Rabbit | 1:1000 | IF, WB | Atlas Antibodies, #HPA038604 |
| Collagen IV | Rabbit | 1:1000 | IF | Bio-Rad, #2150-0140 |
| GAPDH | Goat | 1:1000 | WB | Bio-Rad, #2150-0140 |
| BODIPY 493/503 | NA | 1:2000 | IF | Invitrogen, #D3922 |
| Anti-Rabbit Alexa 555 | Donkey | 1:2000 | IF | Thermo Fisher, #A31572 |
| Anti-Mouse Alexa 488 | Donkey | 1:2000 | IF | Thermo Fisher, #A11001 |
| Phalloidin-ATTO 647N | NA | 1:2000 | IF | MERCK, #65906 |
| Anti-Rabbit IRDye-800 | Donkey | 1:2000 | WB | LI-COR, #D10518-05 |
| Anti-Goat IRDye-680 | Donkey | 1:2000 | WB | LI-COR, #D10504-15 |

**Table S6:**
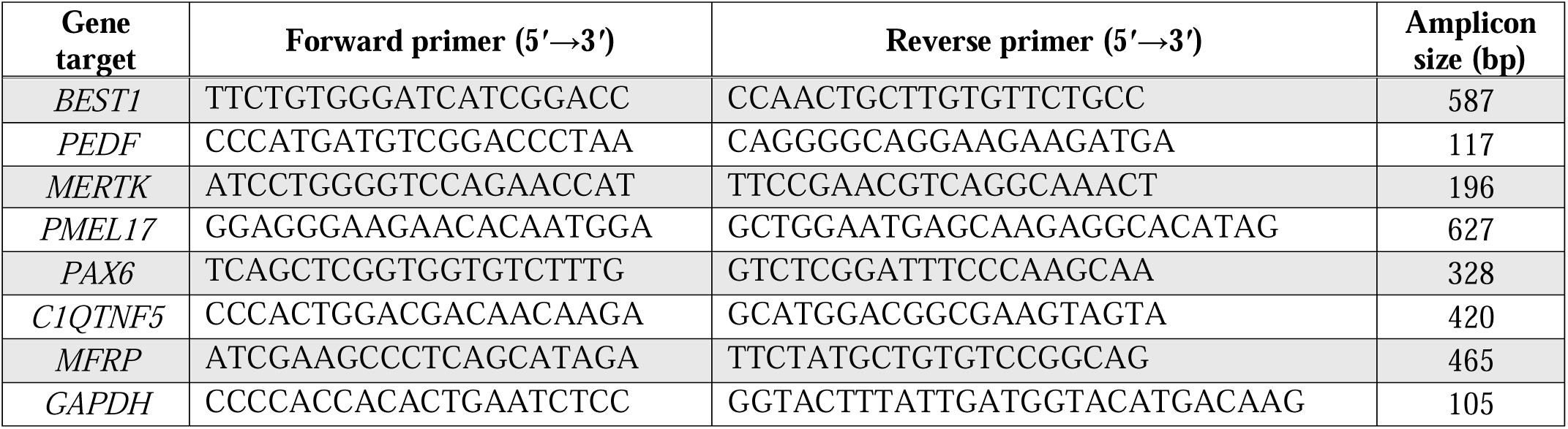
Primer sequences used for reverse transcription quantitative PCR (RT-qPCR). Primer sequences are shown in the 5′→3′ orientation. Expected intron-spanning amplicon sizes were determined from the corresponding transcript sequences.

### Supplemental Figures

**Figure S1:**
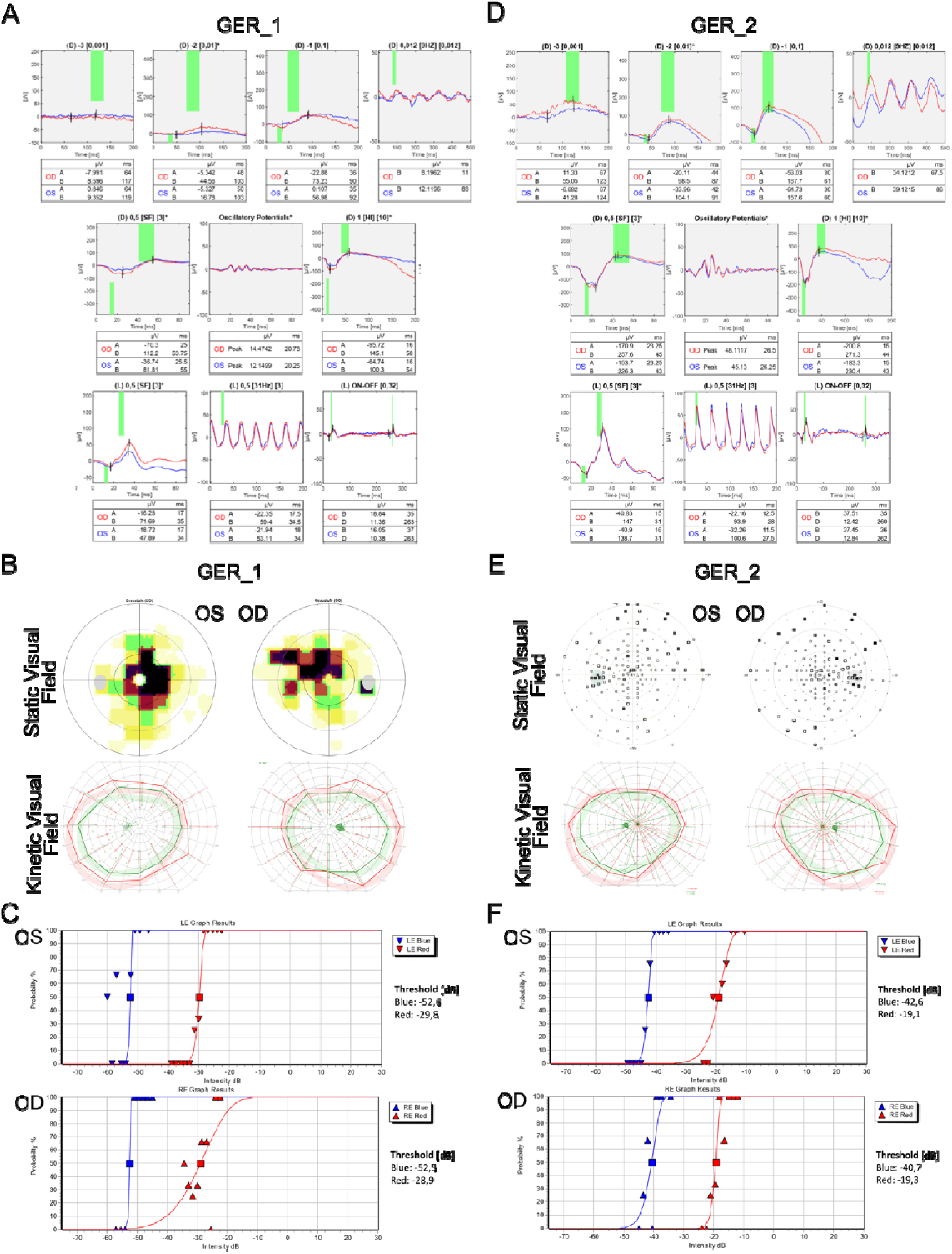
Clinical presentation of GER_1 and GER_2 L-ORD patients: full field electroretinograms (ffERGs) for GER_1 **(A)** and GER_2 **(D)** at 60 and 51 years old, **respectively**. Static Visual Field and Kinetic Visual Field study of GER_1 **(B)** and GER_2 **(E).** Full-Field Stimulus Test (FST) results for both eyes of GER_1 **(C)** and GER_2 **(F)** patients.

**Figure S2:**
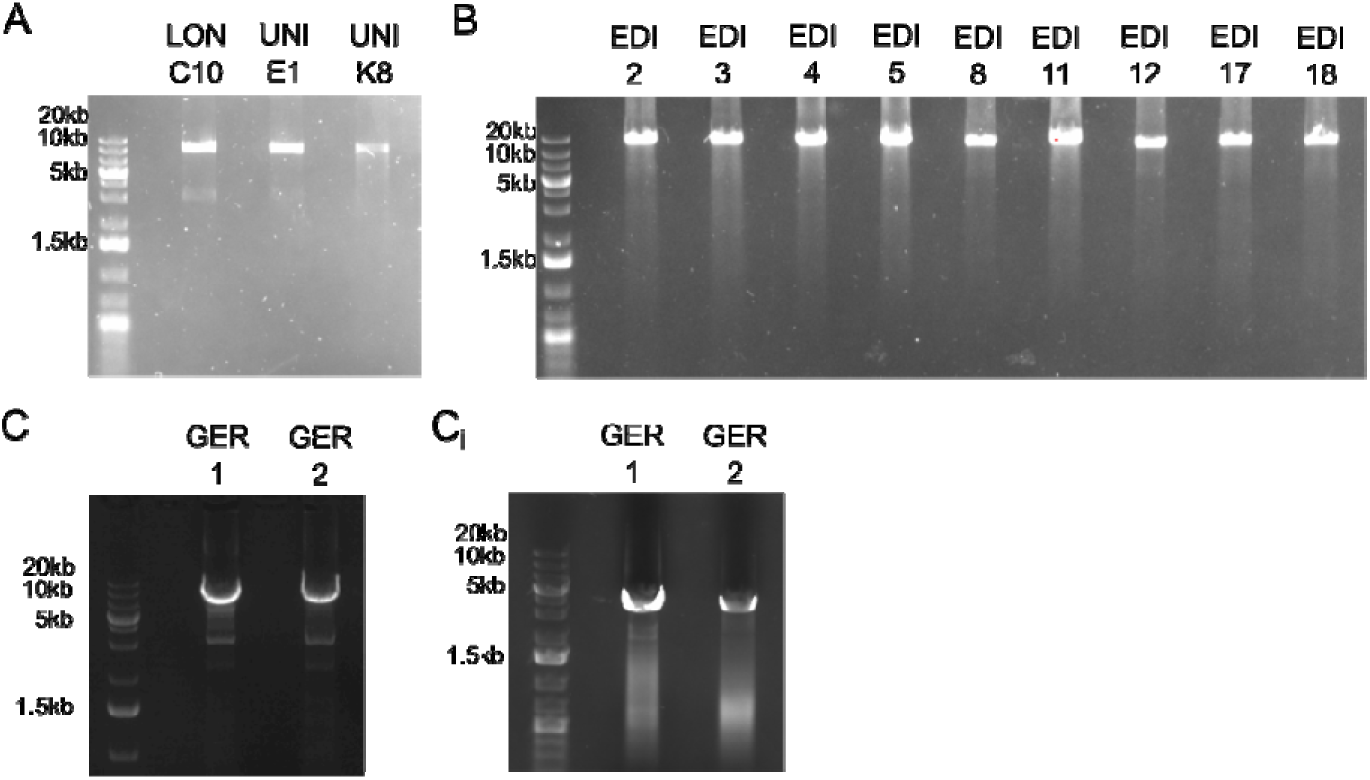
PCR amplification of L-ORD cohort DNA for use in long-range sequencing to identify SNVs. Agarose gel electrophoresis of **(A)** 11.4 kb amplicons from LON_C10, UNI_E1 and UNI_K8; **(B)** 11.4 kb amplicons from EDI_2, EDI_3, EDI_4, EDI_5, EDI_8, EDI_11, EDI_12 EDI_17 and EDI_18; and **(C, Ci)** 8.9-kb and 3.9-kb amplicons, respectively, from GER_1 and GER_2 samples. Non-specific products shorter than 3 kb were excluded during Oxford Nanopore sequencing analysis.

**Figure S3:**
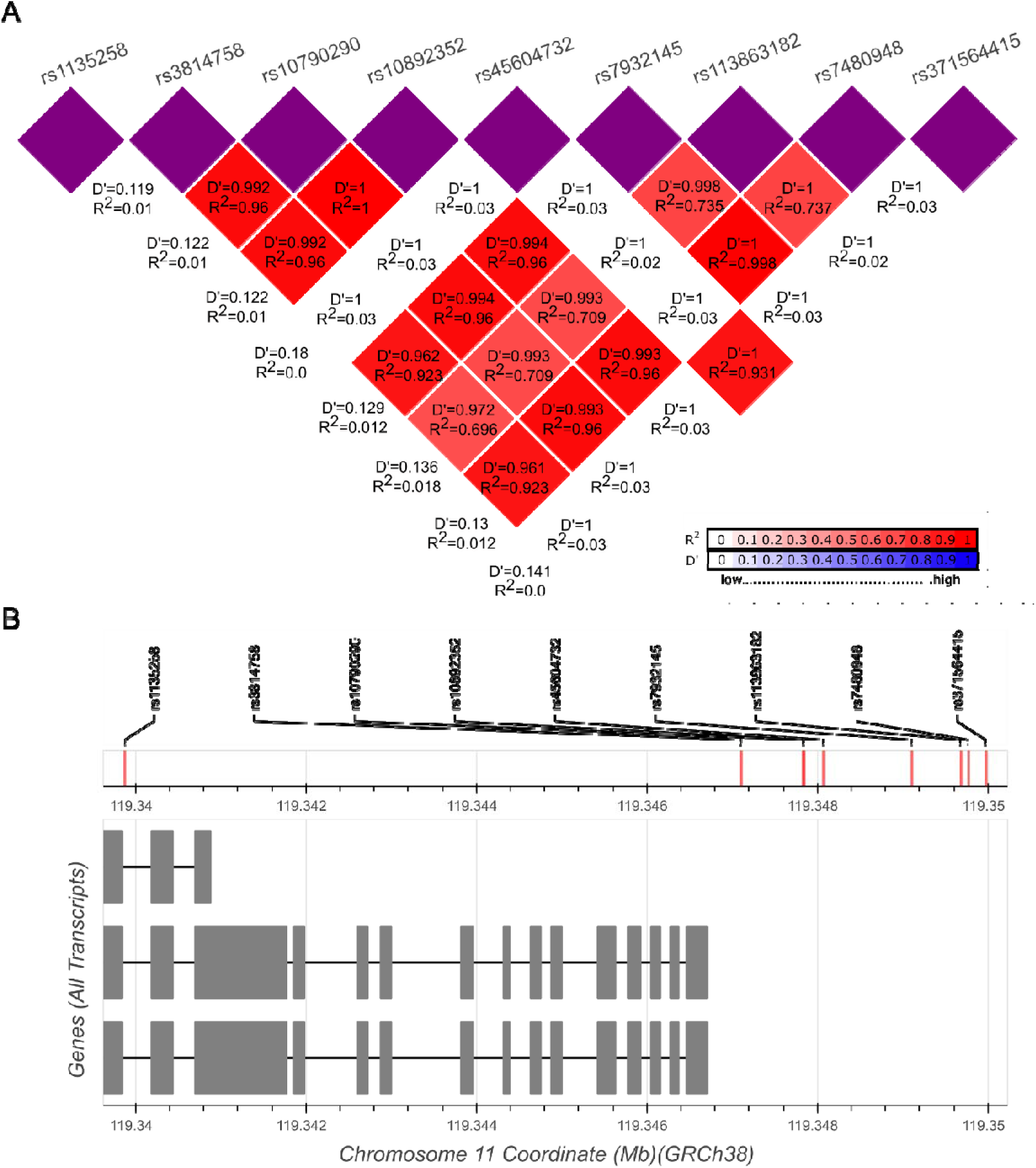
Linkage disequilibrium analysis for variants found in the L-ORD cohort. **(A)** Pairwise linkage disequilibrium matrix showcasing D’ and R2 values calculated using the combined 1000 Genomes Project populations in LDlink **(B)** Variant localization within *MFRP-C1QTNF5* bicistron (GRCh38).

**Figure S4:**
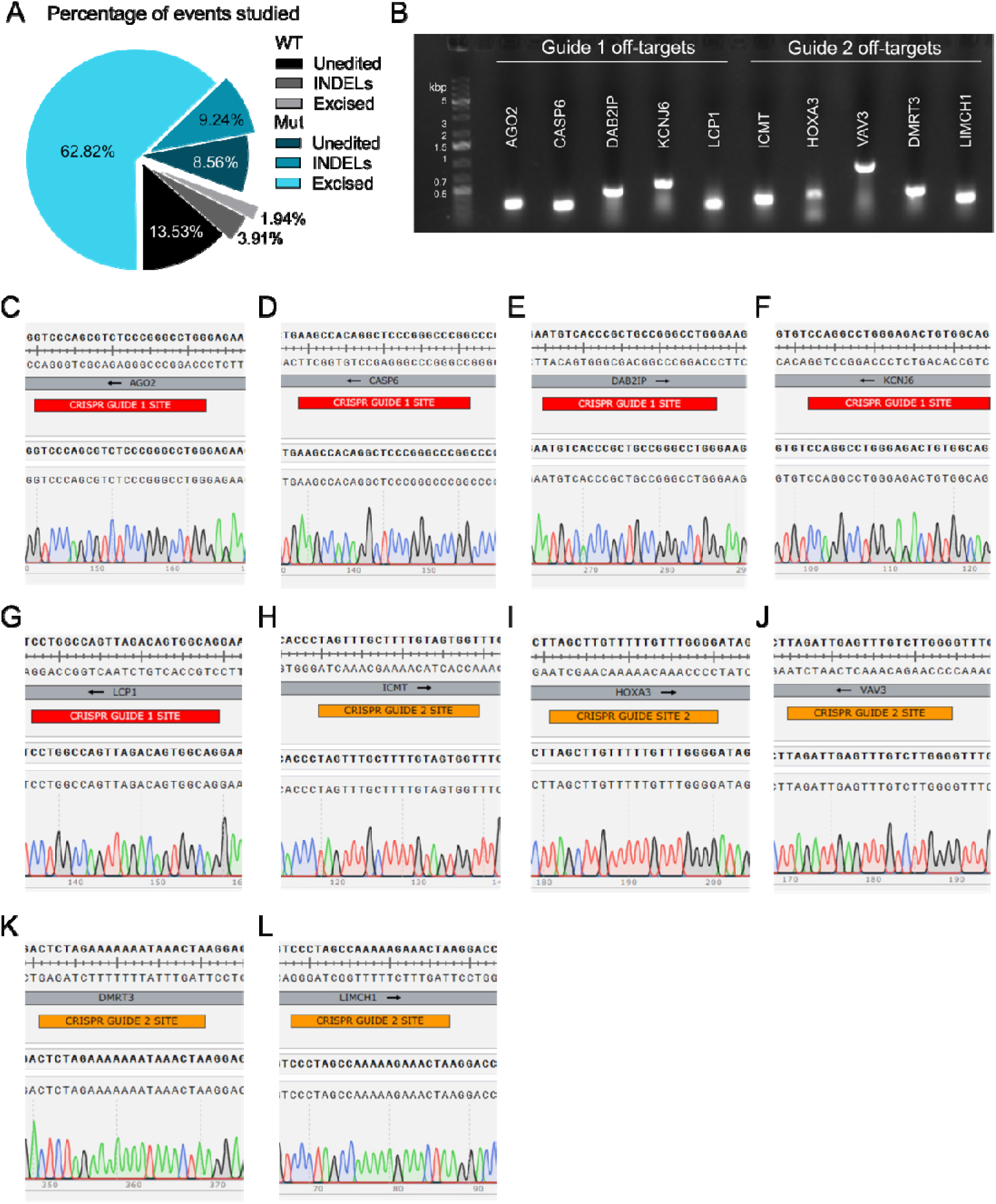
Analysis of editing events and off-targets for the paired guides used to excise the mutant C1QTNF5 locus in iPSCs. **(A)** Average percentage of events occurred in UCLi023-A and LORCF1-Clone1 lines following CRISPR/Cas9 editing identified by long-range PCR Oxford Nanopore sequencing. **(B)** PCR amplification of selected predicted off-target sites for guides 1 and 2. **(C-L)** PCR amplicon Sanger sequencing of predicted off-target loci for guide 1 (AGO2, CASP6, DAB2IP, KCNJ6 and LCP1) and guide 2 (HOXA3, ICMT, VAV3, DMRT3 and LIMCH1) in UCLi023-A line.

**Figure S5:**
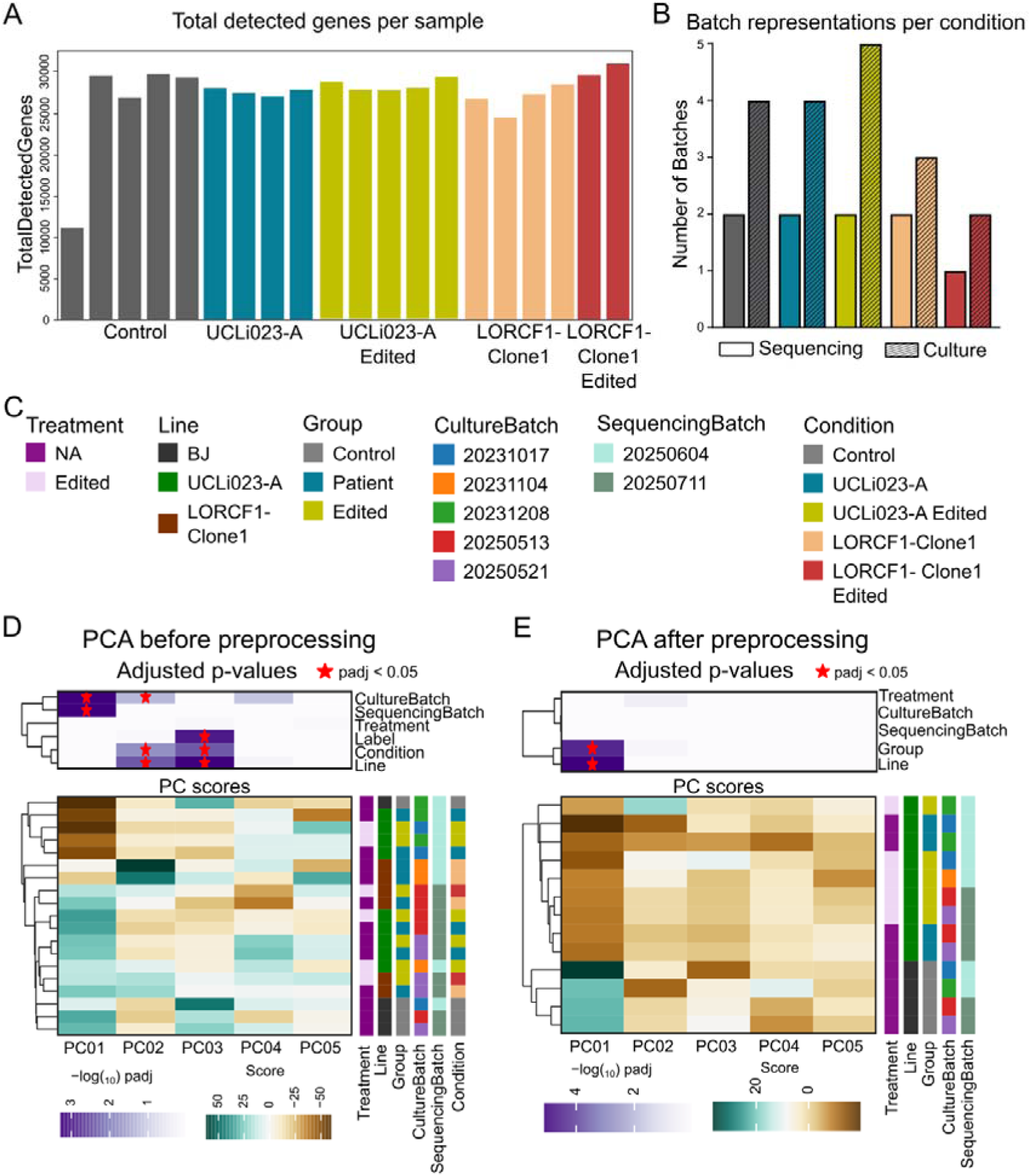
Sample and batch processing. **(A)** Barplot of total number of detected genes per RNA-seq samples Colour denotes the condition (combination of cell line and editing status). **(B)** Barplot of total number of batches per condition. Shading denotes the type of batch (sequencing run or tissue culture batch). **(C)** Diagram of metadata variables capturing the experimental design of the RNA-seq data. **(D-E)** Decoupler plots showing the association between principal components and metadata features before **(D)** and after **(E)** data pre-processing and batch correction.

**Figure S6:**
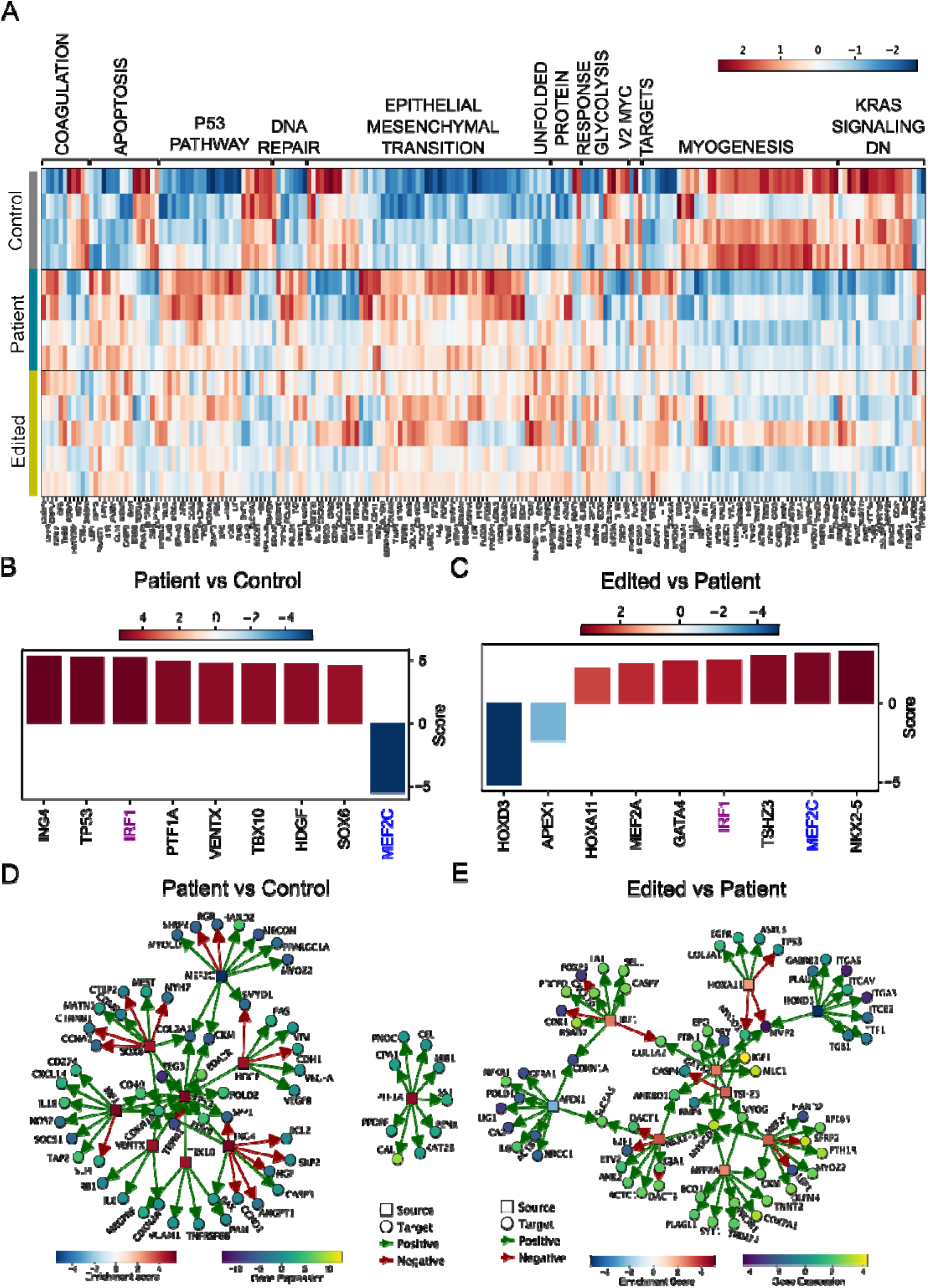
RNA-seq gene, transcript and transcriptional networks analysis. **(A)** Scaled gene expression heatmap of MSigDB hallmarks found to be differentially regulated in patient versus control samples and edited versus patient samples. Individual genes are annotated to their respective hallmarks, which have been ordered using hierarchical clustering. **(B-C)** Transcription factor analysis comparing Patient versus Control samples, and **(C)** Edited versus Patient samples. Transcription factor expression recovered after gene-editing have been annotated in blue; purple denotes those whose expression did not recover. **(D-E)** Regulatory network analysis highlighting transcriptional regulators and downstream targets associated with pathways enriched in **(D)** Patient cells relative to Controls, and **(E)** in Edited cells compared to Patient. Node colour intensity denotes enrichment score, while target node colour reflects relative gene expression. Green and red arrows indicate predicted activating and inhibitory interactions, respectively.

**Figure S7:**
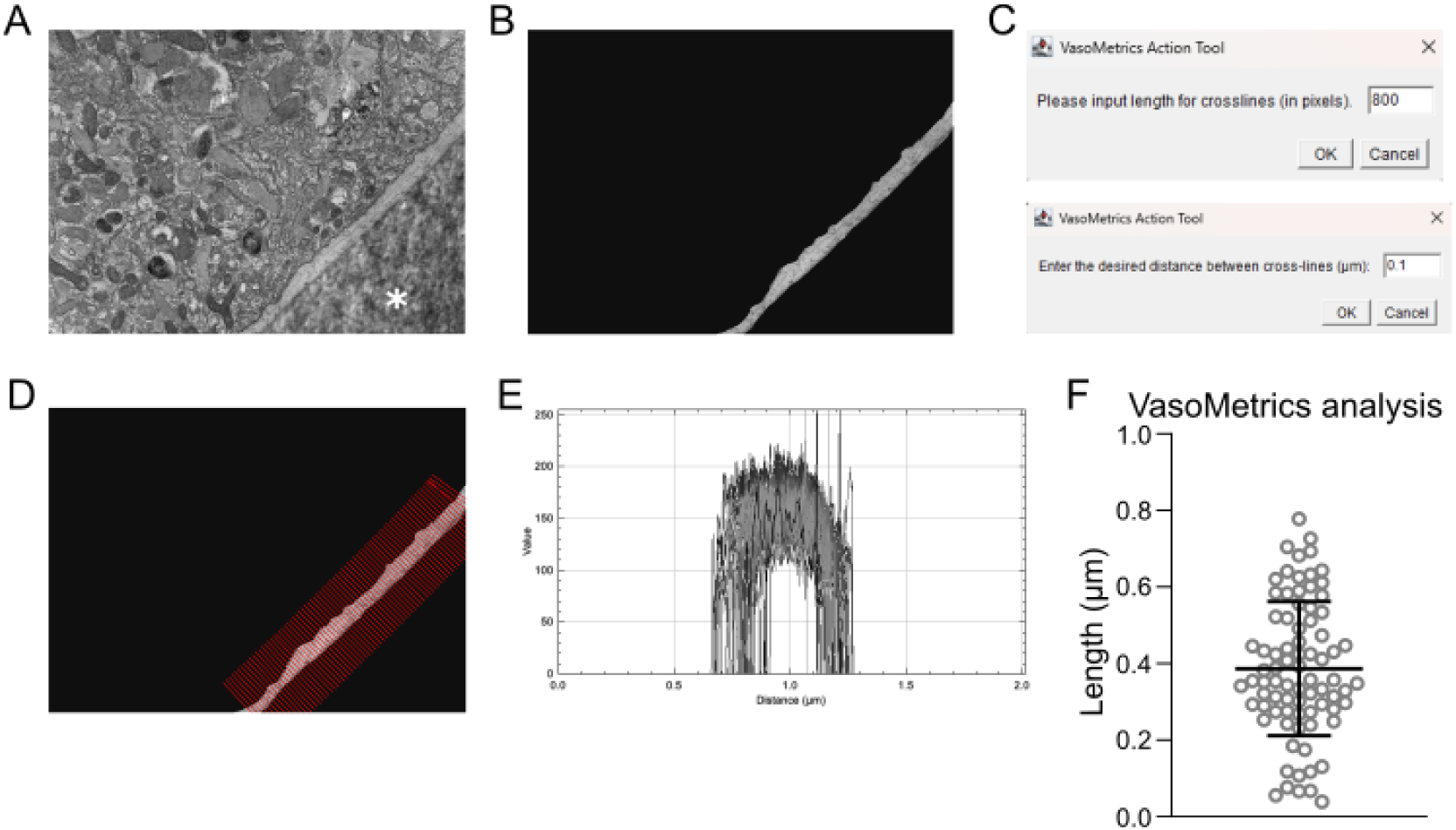
Quantification of RPE basal thickness using VasoMetrics, an automated tool for thickness and diameter quantifications. **(A)** Representative TEM image of RPE’s basal compartment, plated on transwells. **(B)** Segmentation of the basal compartment in FIJI prior to VasoMetrics analysis. **(C)** Line length and spacing parameters used for automated VasoMetrics thickness analysis. **(D)** Representative image displaying basal lamina segmentation using Vasometrics tool. **(E)** Representative intensity profiles generated from individual cross-lines. Structure boundaries were identified from intensity transitions, and thickness was calculated as the distance between the detected boundaries. All images were analysed using identical processing parameters prior to quantification. **(F)** Representative measurement output from VasoMetrics workflow.

**Figure S8:**
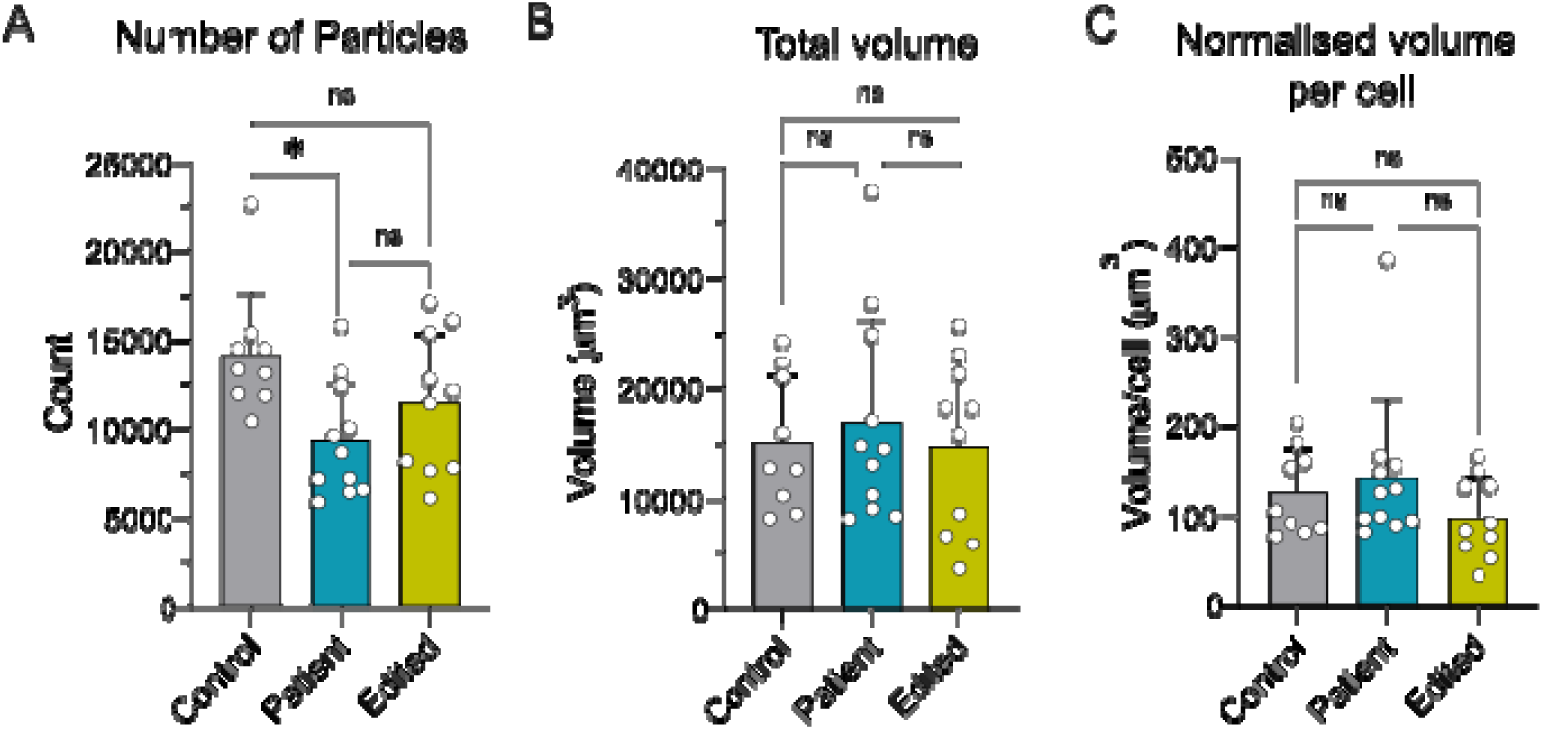
BODIPY-particle analysis in control patient and edited iPSC-derived RPE. **(A)** Total number of segmented BODIPY-positive particles. (N=3, n≥3. *p= 0.0154; ns=not significant). **(B)** Sum of segmented BODIPY-positive particle volumes per image (N=3, n≥3; ns=not significant). **(C)** Segmented BODIPY-positive volume normalised to cell number and image (N=3, n≥3; ns=not significant). Data are shown as mean (SD). N= independent biological replicates; n=technical replicates.

## References

1. Lando, L., and Borooah, S. (2022). Late-Onset Retinal Degeneration: Clinical Perspectives. Clin. Ophthalmol. 16, 3225–3246. 10.2147/OPTH.S362691.

2. Tu, X., and Palczewski, K. (2012). Crystal structure of the globular domain of C1QTNF5: Implications for late-onset retinal macular degeneration. J. Struct. Biol. 180, 439–446. 10.1016/j.jsb.2012.07.011.

3. Tu, X., and Palczewski, K. (2014). The macular degeneration-linked C1QTNF5 (S163) mutation causes higher-order structural rearrangements. J. Struct. Biol. 186, 86–94. 10.1016/j.jsb.2014.02.001.

4. Fernández, A.A.-C., and Carr, A.-J.F. (2025). Late-Onset Retinal Degeneration: Clinical Features and C1QTNF5/CTRP5 Function. Adv. Exp. Med. Biol. 1468, 511–516. 10.1007/978-3-031-76550-6_83.

5. Hayward, C., Shu, X., Cideciyan, A.V., Lennon, A., Barran, P., Zareparsi, S., Sawyer, L., Hendry, G., Dhillon, B., Milam, A.H., et al. (2003). Mutation in a short-chain collagen gene, CTRP5, results in extracellular deposit formation in late-onset retinal degeneration: a genetic model for age-related macular degeneration. Hum. Mol. Genet. 12, 2657–2667. 10.1093/hmg/ddg289.

6. Zhang, P., Quinodoz, M., Ong, C., Ho, J.R.Y., Tang, R.W.C., Tan, T.-E., Chan, C.M., Mathur, R.S., Tay, H.G., Rivolta, C., et al. (2026). Drusenoid macular dystrophies in Singaporean Chinese: first report of Doyne honeycomb retinal dystrophy and late-onset retinal degeneration from Southeast Asia. Ophthalmic Genet., 1–7. 10.1080/13816810.2026.2644217.

7. Miyagishima, K.J., Sharma, R., Nimmagadda, M., Clore-Gronenborn, K., Qureshy, Z., Ortolan, D., Bose, D., Farnoodian, M., Zhang, C., Fausey, A., et al. (2021). AMPK modulation ameliorates dominant disease phenotypes of CTRP5 variant in retinal degeneration. Commun. Biol. 4, 1–16. 10.1038/s42003-021-02872-x.

8. Mandal, M.N.A., Vasireddy, V., Reddy, G.B., Wang, X., Moroi, S.E., Pattnaik, B.R., Hughes, B.A., Heckenlively, J.R., Hitchcock, P.F., Jablonski, M.M., et al. (2006). CTRP5 is a membrane-associated and secretory protein in the RPE and ciliary body and the S163R mutation of CTRP5 impairs its secretion. Invest. Ophthalmol. Vis. Sci. 47, 5505–5513. 10.1167/iovs.06-0312.

9. Stanton, C.M., Borooah, S., Drake, C., Marsh, J.A., Campbell, S., Lennon, A., Soares, D.C., Vallabh, N.A., Sahni, J., Cideciyan, A.V., et al. (2017). Novel pathogenic mutations in C1QTNF5 support a dominant negative disease mechanism in late-onset retinal degeneration. Sci. Rep. 7, 12147. 10.1038/s41598-017-11898-3.

10. Lando, L., and Borooah, S. (2022). Late-Onset Retinal Degeneration: Clinical Perspectives. Clin. Ophthalmol. Auckl. NZ 16, 3225–3246. 10.2147/OPTH.S362691.

11. Aye, K.H., Gupta, R., Talks, S.J., and Browning, A.C. (2010). Treatment of a choroidal neovascular membrane in a patient with late-onset retinal degeneration (L-ORD) with intravitreal Ranibizumab. Eye 24, 1528–1530. 10.1038/eye.2010.71.

12. Ganesh, D., Corradetti, G., and Sadda, S.R. (2023). Macular Neovascularization in a Case of Late-Onset Retinal Degeneration Treated with Aflibercept. Retin. Cases Brief Rep. 10.1097/ICB.0000000000001439.

13. Michaelides, M., Laich, Y., Wong, S.C., Oluonye, N., Zaman, S., Kumaran, N., Kalitzeos, A., Petrushkin, H., Georgiou, M., Tailor, V., et al. (2025). Gene therapy in children with AIPL1-associated severe retinal dystrophy: an open-label, first-in-human interventional study. The Lancet 405, 648–657. 10.1016/S0140-6736(24)02812-5.

14. Bainbridge, J.W.B., Mehat, M.S., Sundaram, V., Robbie, S.J., Barker, S.E., Ripamonti, C., Georgiadis, A., Mowat, F.M., Beattie, S.G., Gardner, P.J., et al. (2015). Long-term effect of gene therapy on Leber’s congenital amaurosis. N. Engl. J. Med. 372, 1887– 1897. 10.1056/NEJMoa1414221.

15. Jacobson, S.G. (2012). Gene Therapy for Leber Congenital Amaurosis Caused by RPE65 Mutations: Safety and Efficacy in 15 Children and Adults Followed Up to 3 Years. Arch. Ophthalmol. 130, 9. 10.1001/archophthalmol.2011.298.

16. Cong, L., Ran, F.A., Cox, D., Lin, S., Barretto, R., Habib, N., Hsu, P.D., Wu, X., Jiang, W., Marraffini, L.A., et al. (2013). Multiplex genome engineering using CRISPR/Cas systems. Science 339, 819–823. 10.1126/science.1231143.

17. Walker, A.J., Graham, C., Greenwood, M., Woodall, M., Maeshima, R., O’Hara-Wright, M., Sanz, D.J., Guerrini, I., Aldossary, A.M., O’Callaghan, C., et al. (2023). Molecular and functional correction of a deep intronic splicing mutation in CFTR by CRISPR-Cas9 gene editing. Mol. Ther. Methods Clin. Dev. 31, 101140. 10.1016/j.omtm.2023.101140.

18. Dua, P.H., Simon, B.M.J., Marley, C.B.E., Feliciano, C.M., Watry, H.L., Cowan, Q.T., Steury, D., Abraham, A., Gilbertson, E.N., Ramey, G.D., et al. (2026). Haplotype editing with CRISPR-Cas9 as a therapeutic approach for dominant-negative missense mutations in NEFL. Mol. Ther. J. Am. Soc. Gene Ther. 34, 1633–1651. 10.1016/j.ymthe.2025.11.026.

19. Miyagishima, K.J., Sharma, R., Nimmagadda, M., Clore-Gronenborn, K., Qureshy, Z., Ortolan, D., Bose, D., Farnoodian, M., Zhang, C., Fausey, A., et al. (2021). AMPK modulation ameliorates dominant disease phenotypes of CTRP5 variant in retinal degeneration. Commun. Biol. 4, 1360. 10.1038/s42003-021-02872-x.

20. Li, R.T.H., Roman, A.J., Sumaroka, A., Stanton, C.M., Swider, M., Garafalo, A.V., Heon, E., Vincent, A., Wright, A.F., Megaw, R., et al. (2023). Treatment Strategy With Gene Editing for Late-Onset Retinal Degeneration Caused by a Founder Variant in C1QTNF5. Invest. Ophthalmol. Vis. Sci. 64, 33. 10.1167/iovs.64.15.33.

21. Alonso-Carriazo Fernández, A., Ashley-Norman, P., Butt, Z., Moosajee, M., and Carr, A.-J.F. (2023). Establishment and characterization of an iPSC line (UCLi023-A) derived from a Late-Onset Retinal Degeneration patient carrying a founder mutation in C1QTNF5. Stem Cell Res. 69, 103110. 10.1016/j.scr.2023.103110.

22. Regent, F., Morizur, L., Lesueur, L., Habeler, W., Plancheron, A., Ben M’Barek, K., and Monville, C. (2019). Automation of human pluripotent stem cell differentiation toward retinal pigment epithelial cells for large-scale productions. Sci. Rep. 9, 10646. 10.1038/s41598-019-47123-6.

23. Radeke, M.J., Coffey, P., and Radeke, C.M. (2024). Serum-Free Methods for Derivation of Stem Cell-Derived Retinal Pigment Epithelial Cells and Related Cells, Compositions, Methods, and Systems. US Patent No. W0/2024/264020.

24. Kumar, A., Bhanja, A., Bhattacharyya, J., and Jaganathan, B.G. (2016). Multiple roles of CD90 in cancer. Tumour Biol. J. Int. Soc. Oncodevelopmental Biol. Med. 37, 11611– 11622. 10.1007/s13277-016-5112-0.

25. Choudhary, P., and Whiting, P.J. (2016). A strategy to ensure safety of stem cell-derived retinal pigment epithelium cells. Stem Cell Res. Ther. 7, 127. 10.1186/s13287-016-0380-6.

26. Bai, X., Dilworth, D.J., Weng, Y.-C., and Gould, D.B. (2009). Developmental distribution of collagen IV isoforms and relevance to ocular diseases. Matrix Biol. J. Int. Soc. Matrix Biol. 28, 194–201. 10.1016/j.matbio.2009.02.004.

27. Escher, P., Schorderet, D.F., and Cottet, S. (2011). Altered expression of the transcription factor Mef2c during retinal degeneration in Rpe65-/- mice. Invest. Ophthalmol. Vis. Sci. 52, 5933–5940. 10.1167/iovs.10-6978.

28. Kuntz, C.A., Jacobson, S.G., Cideciyan, A.V., Li, Z.Y., Stone, E.M., Possin, D., and Milam, A.H. (1996). Sub-retinal pigment epithelial deposits in a dominant late-onset retinal degeneration. Invest. Ophthalmol. Vis. Sci. 37, 1772–1782.

29. Chen, Z., Chen, C., Gong, W., Li, J., and Xing, Y. (2010). Integrin-alpha5 mediates epidermal growth factor-induced retinal pigment epithelial cell proliferation and migration. Pathobiology 77, 88–95. 10.1159/000278290.

30. Milam, A.H., Curcio, C.A., Cideciyan, A.V., Saxena, S., John, S.K., Kruth, H.S., Malek, G., Heckenlively, J.R., Weleber, R.G., and Jacobson, S.G. (2000). Dominant late-onset retinal degeneration with regional variation of sub-retinal pigment epithelium deposits, retinal function, and photoreceptor degeneration. Ophthalmology 107, 2256–2266. 10.1016/S0161-6420(00)00419-X.

31. Hou, X., Han, Q.-H., Hu, D., Tian, L., Guo, C.-M., Du, H.-J., Zhang, P., Wang, Y.-S., and Hui, Y.-N. (2009). Mechanical force enhances MMP-2 activation via p38 signaling pathway in human retinal pigment epithelial cells. Graefes Arch. Clin. Exp. Ophthalmol. 247, 1477–1486. 10.1007/s00417-009-1135-1.

32. Tu, X., and Palczewski, K. (2014). The macular degeneration-linked C1QTNF5 (S163) mutation causes higher-order structural rearrangements. J. Struct. Biol. 186, 86–94. 10.1016/j.jsb.2014.02.001.

33. Ravera, S., Puddu, A., Bertola, N., Verzola, D., Russo, E., Maggi, D., and Panfoli, I. (2024). IGF-1 Signaling Modulates Oxidative Metabolism and Stress Resistance in ARPE-19 Cells Through PKM2 Function. Int. J. Mol. Sci. 25, 13640. 10.3390/ijms252413640.

34. Dinculescu, A., Min, S.-H., Dyka, F.M., Deng, W.-T., Stupay, R.M., Chiodo, V., Smith, W.C., and Hauswirth, W.W. (2015). Pathological Effects of Mutant C1QTNF5 (S163R) Expression in Murine Retinal Pigment Epithelium. Invest. Ophthalmol. Vis. Sci. 56, 6971–6980. 10.1167/iovs.15-17166.

35. Miyagishima, K.J., Sharma, R., Nimmagadda, M., Clore-Gronenborn, K., Qureshy, Z., Ortolan, D., Bose, D., Farnoodian, M., Zhang, C., Fausey, A., et al. (2021). AMPK modulation ameliorates dominant disease phenotypes of CTRP5 variant in retinal degeneration. Commun. Biol. 4, 1360. 10.1038/s42003-021-02872-x.

36. Alonso-Carriazo Fernández, A., Ashley-Norman, P., Butt, Z., Moosajee, M., and Carr, A.-J.F. (2023). Establishment and characterization of an iPSC line (UCLi023-A) derived from a Late-Onset Retinal Degeneration patient carrying a founder mutation in C1QTNF5. Stem Cell Res. 69, 103110. 10.1016/j.scr.2023.103110.

37. Shin, J.W., Hong, E.P., Park, S.S., Choi, D.E., Seong, I.S., Whittaker, M.N., Kleinstiver, B.P., Chen, R.Z., and Lee, J.-M. (2022). Allele-specific silencing of the gain-of-function mutation in Huntington’s disease using CRISPR/Cas9. JCI Insight 7. 10.1172/jci.insight.141042.

38. Christie, K.A., Robertson, L.J., Conway, C., Blighe, K., DeDionisio, L.A., Chao-Shern, C., Kowalczyk, A.M., Marshall, J., Turnbull, D., Nesbit, M.A., et al. (2020). Mutation-Independent Allele-Specific Editing by CRISPR-Cas9, a Novel Approach to Treat Autosomal Dominant Disease. Mol. Ther. 28, 1846–1857. 10.1016/j.ymthe.2020.05.002.

39. Monteys, A.M., Ebanks, S.A., Keiser, M.S., and Davidson, B.L. (2017). CRISPR/Cas9 Editing of the Mutant Huntingtin Allele In Vitro and In Vivo. Mol. Ther. 25, 12–23. 10.1016/j.ymthe.2016.11.010.

40. Mandal, M.N.A., Vasireddy, V., Jablonski, M.M., Wang, X., Heckenlively, J.R., Hughes, B.A., Reddy, G.B., and Ayyagari, R. (2006). Spatial and temporal expression of MFRP and its interaction with CTRP5. Invest. Ophthalmol. Vis. Sci. 47, 5514–5521. 10.1167/iovs.06-0449.

41. Chavali, V.R.M., Sommer, J.R., Petters, R.M., and Ayyagari, R. (2010). Identification of a Promoter for the Human C1q-Tumor Necrosis Factor–Related Protein-5 Gene Associated with Late-Onset Retinal Degeneration. Invest. Ophthalmol. Vis. Sci. 51, 5499–5507. 10.1167/iovs.10-5543.

42. Tworak, A., Smidak, R., Rodrigues Menezes, C., Du, S.W., Suh, S., Choi, E.H., Imanishi, S.S., Dong, Z., Lewandowski, D., Fong, K.E., et al. MFRP is a molecular hub that organizes the apical membrane of RPE cells by engaging in interactions with specific proteins and lipids. Proc. Natl. Acad. Sci. U. S. A. 122, e2425523122. 10.1073/pnas.2425523122.

43. Tu, X., and Palczewski, K. (2012). Crystal structure of the globular domain of C1QTNF5: Implications for late-onset retinal macular degeneration. J. Struct. Biol. 180, 439–446. 10.1016/j.jsb.2012.07.011.

44. Chekuri, A., Zientara-Rytter, K., Soto-Hermida, A., Borooah, S., Voronchikhina, M., Biswas, P., Kumar, V., Goodsell, D., Hayward, C., Shaw, P., et al. (2019). Late-onset retinal degeneration pathology due to mutations in CTRP5 is mediated through HTRA1. Aging Cell 18, e13011. 10.1111/acel.13011.

45. Almoallem, B., Arno, G., De Zaeytijd, J., Verdin, H., Balikova, I., Casteels, I., de Ravel, T., Hull, S., Suzani, M., Destrée, A., et al. (2020). The majority of autosomal recessive nanophthalmos and posterior microphthalmia can be attributed to biallelic sequence and structural variants in MFRP and PRSS56. Sci. Rep. 10, 1289. 10.1038/s41598-019-57338-2.

46. Zhou, M., Geathers, J.S., Grillo, S.L., Weber, S.R., Wang, W., Zhao, Y., and Sundstrom, J.M. (2020). Role of Epithelial-Mesenchymal Transition in Retinal Pigment Epithelium Dysfunction. Front. Cell Dev. Biol. 8, 501. 10.3389/fcell.2020.00501.

47. Wasmann, R.A., Klein Wassink-Ruiter, J.S., Sundin, O.H., Morales, E., Verheij, J.B.G.M., and Pott, J.-W.R. (2014). Novel membrane frizzled-related protein (MFRP) gene mutation as cause of posterior microphthalmia resulting in high hyperopia with macular folds. Acta Ophthalmol. (Copenh.) 92, 276–281. 10.1111/aos.12105.

48. Boles, N.C., Fernandes, M., Swigut, T., Srinivasan, R., Schiff, L., Rada-Iglesias, A., Wang, Q., Saini, J.S., Kiehl, T., Stern, J.H., et al. (2020). Epigenomic and Transcriptomic Changes During Human RPE EMT in a Stem Cell Model of Epiretinal Membrane Pathogenesis and Prevention by Nicotinamide. Stem Cell Rep. 14, 631–647. 10.1016/j.stemcr.2020.03.009.

49. Zhou, S., Taskintuna, K., Hum, J., Gulati, J., Olaya, S., Steinman, J., and Golestaneh, N. (2024). PGC-1α repression dysregulates lipid metabolism and induces lipid droplet accumulation in the retinal pigment epithelium. Cell Death Dis. 15, 385. 10.1038/s41419-024-06762-y.

50. Sundin, O.H., Leppert, G.S., Silva, E.D., Yang, J.-M., Dharmaraj, S., Maumenee, I.H., Santos, L.C., Parsa, C.F., Traboulsi, E.I., Broman, K.W., et al. (2005). Extreme hyperopia is the result of null mutations in MFRP, which encodes a Frizzled-related protein. Proc. Natl. Acad. Sci. U. S. A. 102, 9553–9558. 10.1073/pnas.0501451102.

51. Zheng, Z., Li, S., Su, J., Leung, A.W.-S., Lam, T.-W., and Luo, R. (2022). Symphonizing pileup and full-alignment for deep learning-based long-read variant calling. Nat. Comput. Sci. 2, 797–803. 10.1038/s43588-022-00387-x.

52. Martin, M., Patterson, M., Garg, S., Fischer, S.O., Pisanti, N., Klau, G.W., Schöenhuth, A., and Marschall, T. (2016). WhatsHap: fast and accurate read-based phasing. Preprint at bioRxiv, 10.1101/085050 https://doi.org/10.1101/085050.

53. Robinson, J.T., Thorvaldsdóttir, H., Winckler, W., Guttman, M., Lander, E.S., Getz, G., and Mesirov, J.P. (2011). Integrative genomics viewer. Nat. Biotechnol. 29, 24–26. 10.1038/nbt.1754.

54. Landrum, M.J., Lee, J.M., Riley, G.R., Jang, W., Rubinstein, W.S., Church, D.M., and Maglott, D.R. (2014). ClinVar: public archive of relationships among sequence variation and human phenotype. Nucleic Acids Res. 42, D980–D985. 10.1093/nar/gkt1113.

55. Chen, S., Francioli, L.C., Goodrich, J.K., Collins, R.L., Kanai, M., Wang, Q., Alföldi, J., Watts, N.A., Vittal, C., Gauthier, L.D., et al. (2024). A genomic mutational constraint map using variation in 76,156 human genomes. Nature 625, 92–100. 10.1038/s41586-023-06045-0.

56. Machiela, M.J., and Chanock, S.J. (2015). LDlink: a web-based application for exploring population-specific haplotype structure and linking correlated alleles of possible functional variants. Bioinformatics 31, 3555–3557. 10.1093/bioinformatics/btv402.

57. Carter, D.A., Smart, M.J.K., Letton, W.V.G., Ramsden, C.M., Nommiste, B., Chen, L.L., Fynes, K., Muthiah, M.N., Goh, P., Lane, A., et al. (2016). Mislocalisation of BEST1 in iPSC-derived retinal pigment epithelial cells from a family with autosomal dominant vitreoretinochoroidopathy (ADVIRC). Sci. Rep. 6, 33792. 10.1038/srep33792.

58. Ramsden, C.M., Nommiste, B., R Lane, A., Carr, A.-J.F., Powner, M.B., J K Smart, M., Chen, L.L., Muthiah, M.N., Webster, A.R., Moore, A.T., et al. (2017). Rescue of the MERTK phagocytic defect in a human iPSC disease model using translational read-through inducing drugs. Sci. Rep. 7, 51. 10.1038/s41598-017-00142-7.

59. Li, H. (2018). Minimap2: pairwise alignment for nucleotide sequences. Bioinformatics 34, 3094–3100. 10.1093/bioinformatics/bty191.

60. Li, H., Handsaker, B., Wysoker, A., Fennell, T., Ruan, J., Homer, N., Marth, G., Abecasis, G., Durbin, R., and 1000 Genome Project Data Processing Subgroup (2009). The Sequence Alignment/Map format and SAMtools. Bioinformatics 25, 2078–2079. 10.1093/bioinformatics/btp352.

61. Pliatsika, V., and Rigoutsos, I. (2015). “Off-Spotter”: very fast and exhaustive enumeration of genomic lookalikes for designing CRISPR/Cas guide RNAs. Biol. Direct 10, 4. 10.1186/s13062-015-0035-z.

62. Conant, D., Hsiau, T., Rossi, N., Oki, J., Maures, T., Waite, K., Yang, J., Joshi, S., Kelso, R., Holden, K., et al. (2022). Inference of CRISPR Edits from Sanger Trace Data. CRISPR J. 5, 123–130. 10.1089/crispr.2021.0113.

63. Regent, F., Morizur, L., Lesueur, L., Habeler, W., Plancheron, A., Ben M’Barek, K., and Monville, C. (2019). Automation of human pluripotent stem cell differentiation toward retinal pigment epithelial cells for large-scale productions. Sci. Rep. 9, 10646. 10.1038/s41598-019-47123-6.

64. Meyer, N., Chase, L., and Stankewicz, C. (2017). Macs-based purification of stem cell-derived retinal pigment epithelium.

65. McDowell, K.P., Berthiaume, A.-A., Tieu, T., Hartmann, D.A., and Shih, A.Y. (2021). VasoMetrics: unbiased spatiotemporal analysis of microvascular diameter in multi-photon imaging applications. Quant. Imaging Med. Surg. 11, 969–982. 10.21037/qims-20-920.

